# Benchmarking spatial cell-type colocalization under heterogeneous tissue composition

**DOI:** 10.64898/2026.12.06.771780

**Authors:** Yoolkyu Park, Hungi Jung

## Abstract

In multiplexed imaging cytometry, the choice of reference population and spatial null model can reverse the sign of a cell-type colocalization conclusion even when the cells and contact definition remain unchanged. We evaluated widely used spatial colocalization workflows at a fixed contact radius across complementary controlled simulations and two breast cancer imaging mass cytometry (IMC) cohorts (METABRIC and Basel), matching spatial geometry, background designs, or eligible tissue cores within each comparison. In METABRIC, changing the reference population from all cells to non-epithelial cells switched fibroblast–CD8 T-cell conclusions from multiplicity-adjusted enrichment to depletion across three workflow families: global label permutation, spatial generalized additive modeling, and tile shuffling. Descriptive analyses restricted to identical tissue cores confirmed opposite signs across all three families. In paired simulations, image-wide permutation tests frequently rejected under spatially varying composition without local interaction, whereas spatially conditioned workflows reduced composition-driven rejection while trading off weak-clustering detection against sensitivity to abrupt tissue boundaries. A version-specific audit of CRAWDAD v1.0.1 further documented sign reversals across shuffle widths in both cohorts, with narrow-width METABRIC direction sensitive to orientation and matched-index shuffle realization, and isolated fixed-buffer anchoring behind pervasive negative rejection under uniform rare-cell labeling where matched standard tile shuffling showed little or no rejection. Colocalization studies should explicitly report the reference population, null model, spatial scale, and software version alongside matched sensitivity checks.

## 1 Introduction

Consider a fibroblast in the stroma of a breast tumor. To decide whether CD8 T cells occur unusually often among its neighbors, one could compare the observed count with the fraction of CD8 T cells in the entire section. One could also use their fraction among non-epithelial cells. If most CD8 T cells lie outside the epithelium, the second comparison may set a higher expectation. A single count can then indicate an excess under the first comparison and a deficit under the second (Figure 1).

**Figure 1.**
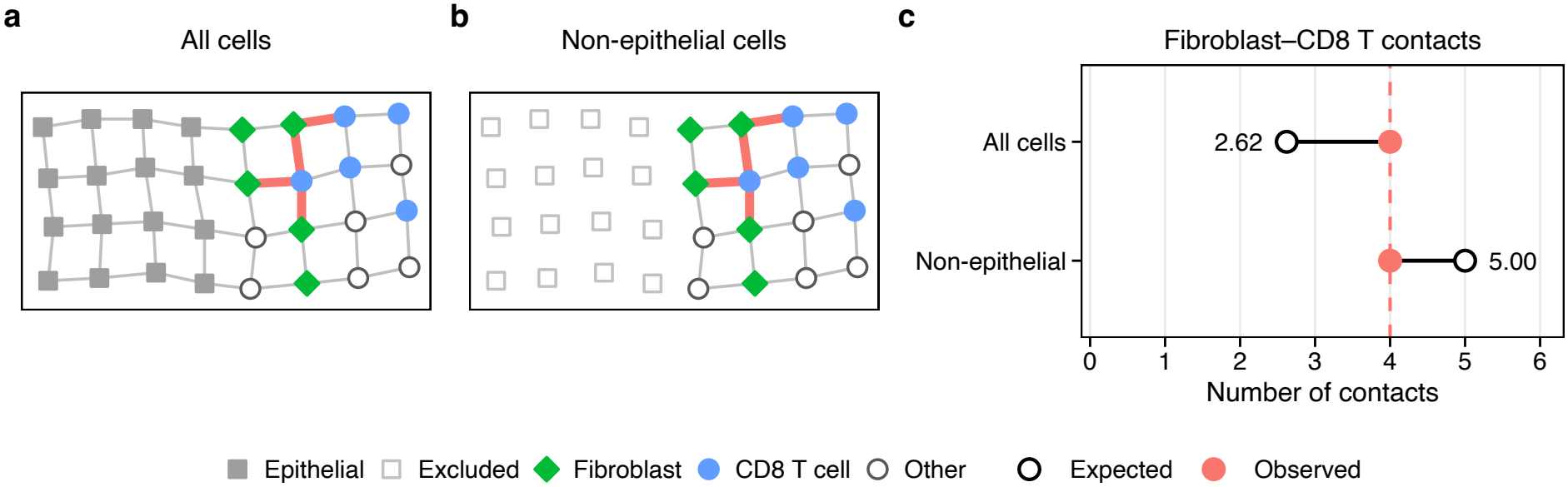
Expected contacts under two reference populations. (a) In this schematic graph (32 cells in arbitrary drawing coordinates with contact threshold 22), edges join cells within the contact radius across all 32 cells (52 eligible edges). Four edges link fibroblasts to CD8 T cells (thick lines). (b) Excluding the 16 epithelial cells leaves 16 non-epithelial cells and 24 eligible edges, while the four fibroblast–CD8 T-cell contacts remain unchanged. (c) With five fibroblasts and five CD8 T cells, the expected number of such contacts under uniform random labeling is the number of eligible edges multiplied by 2(5)(5)*/*[*n*(*n −* 1)], where *n* is the number of eligible positions. The four observed contacts exceed the expectation for all cells (2.62) and fall below the expectation for non-epithelial cells (5.00).

Multiplexed imaging cytometry resolves individual cells across tumor boundaries [1, 2]. In spatial point-process theory, distinguishing local interaction from spatially varying composition depends critically on the null hypothesis, such as random labeling versus population independence or location-dependent independent marking [3–7]. The distinction matters when the distribution of immune cells relative to tumor epithelium is used to study immune exclusion [8, 9].

Existing methods preserve different features of the tissue. Permuting labels across an image preserves the overall number of cells of each type [10–13]. Restricting permutations to tiles also preserves local counts, at a scale set by the tile width [14]. Other approaches estimate spatially varying intensities [15], adjust for spatial position by regression [16], or fit mixed-effects models to pairwise *L*-function summaries whose software also supports inhomogeneous intensity weighting [17]. Two studies can therefore use the same definition of a neighbor and compare the observed contacts with quite different expectations.

Previous cytometry audits and benchmarks have highlighted ambiguity in fluorescence colocalization metrics [18], evaluated IMC segmentation and neighborhood workflows [19], compared the statistical power of spatial colocalization metrics in simulations and cancer cohorts [20], and documented sign changes across shuffle widths [14]. However, a high detection rate under an imposed interaction is hard to interpret if the same test also rejects frequently under spatially varying composition alone, or if software counting rules distort scores for narrow widths or rare cell types. Here we evaluate how these null-model and implementation choices affect ten widely used spatial-omics workflows at a fixed 20 *µ*m contact radius: we pair composition-only null and interaction simulations on matched spatial backgrounds in single sections and multi-patient cohorts, repeat patient-tissue reference-population comparisons across seven settings on the exact intersection of 698 eligible METABRIC cores to separate changes in the reference model from changes in the sample, and audit CRAWDAD v1.0.1 to distinguish counting-rule and orientation sensitivity from persistent rare-cell overrejection.

## 2 Materials and Methods

### 2.1 Contact and background composition

We treated two distinct cells as neighbors if their centers were at most 20 *µ*m apart. The *reference population* comprises the cells eligible to enter the comparison. For a permutation test it determines which positions can exchange labels. The *shuffle width* is the side length of a square tile within which labels can move. It can vary independently of the contact radius.

We selected ten workflows spanning image-wide random labeling, spatially restricted shuffling, intensity estimation, and regression (Table 1). We count the two imcRtools statistics and the two spicyR intensity specifications separately, whereas tile widths are settings of a single workflow. Because the workflows have different input requirements and runtimes, they were evaluated across complementary experiments with matched backgrounds or matched cores within each applicable comparison: KAMP was evaluated in single-section simulations only; homogeneous and inhomogeneous spicyR require multi-patient cohorts and were evaluated as single-cohort zero-intercept tests in simulated cohorts and tissue cohorts (Tables S1, S2, and S4B); eight primary settings entered the matched single-section null-versus-clustering benchmark (Figure 2 and Table S4A); seven settings entered the 698-core matched METABRIC reference comparison (Figure 3a and Table S6A); and CRAWDAD v1.0.1 was evaluated on 100 sampled cores per tissue cohort and in rare-cell simulations (Figure 3b, Tables S5 and S6B). The Supplementary Methods and Tables S1–S2 detail the exact coverage and effective sample sizes of each workflow.

**Figure 2.**
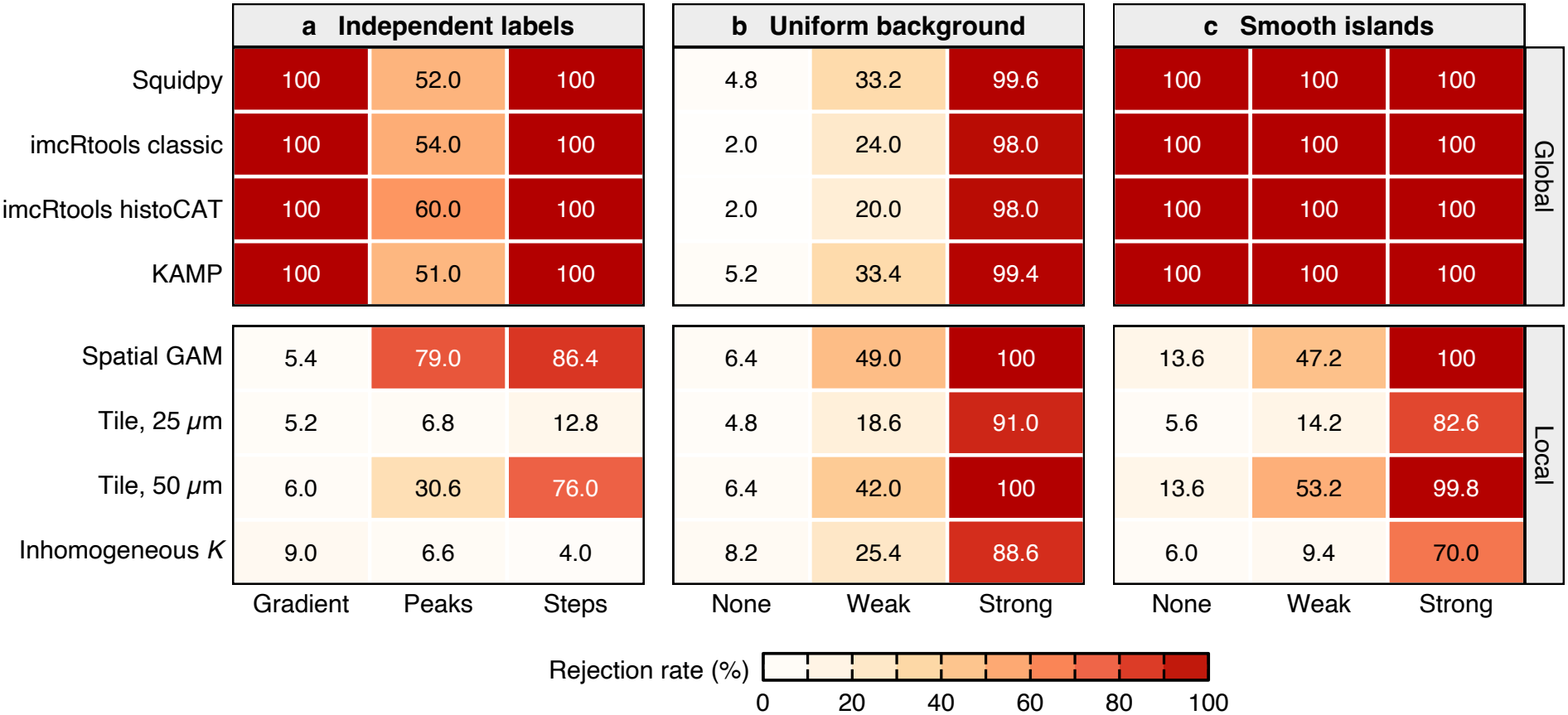
Rejection rates for same-type contacts in simulated sections. (a) Spatially varying backgrounds with labels drawn independently given position. (b, c) Uniform and smooth-island backgrounds with no interaction (None) and weak or strong clustering (interaction coefficients 0.04 and 0.15). Cell entries give inclusive upper-tail rejection percentages (*p ≤* 0.05) across 50 spatial patterns, using one labeling per pattern for each imcRtools statistic and ten for the other workflows (Tables S1 and S4A).

**Figure 3.**
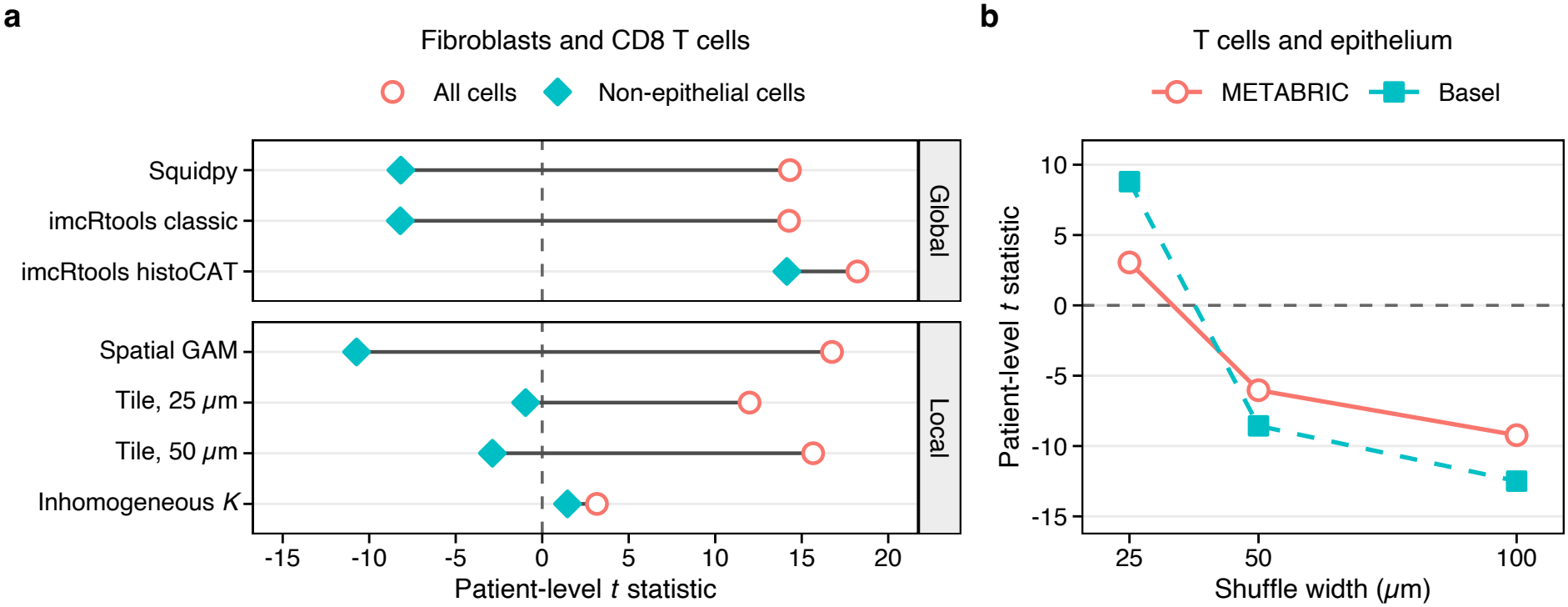
Patient-level *t* statistics on matched tissue cores. (a) Lines join results for the two reference populations across seven workflow settings on the same 698 METABRIC cores from 636 patients. (b) CRAWDAD v1.0.1 compares epithelial cells with CD8 T cells in METABRIC (87 cores, 85 patients) and with all T cells in Basel (100 cores, 92 patients). We used the original counting rule and retained only cores with finite scores at all three widths. Table S6 reports the mean scores, *t* statistics, and sensitivity checks.

**Table 1.**
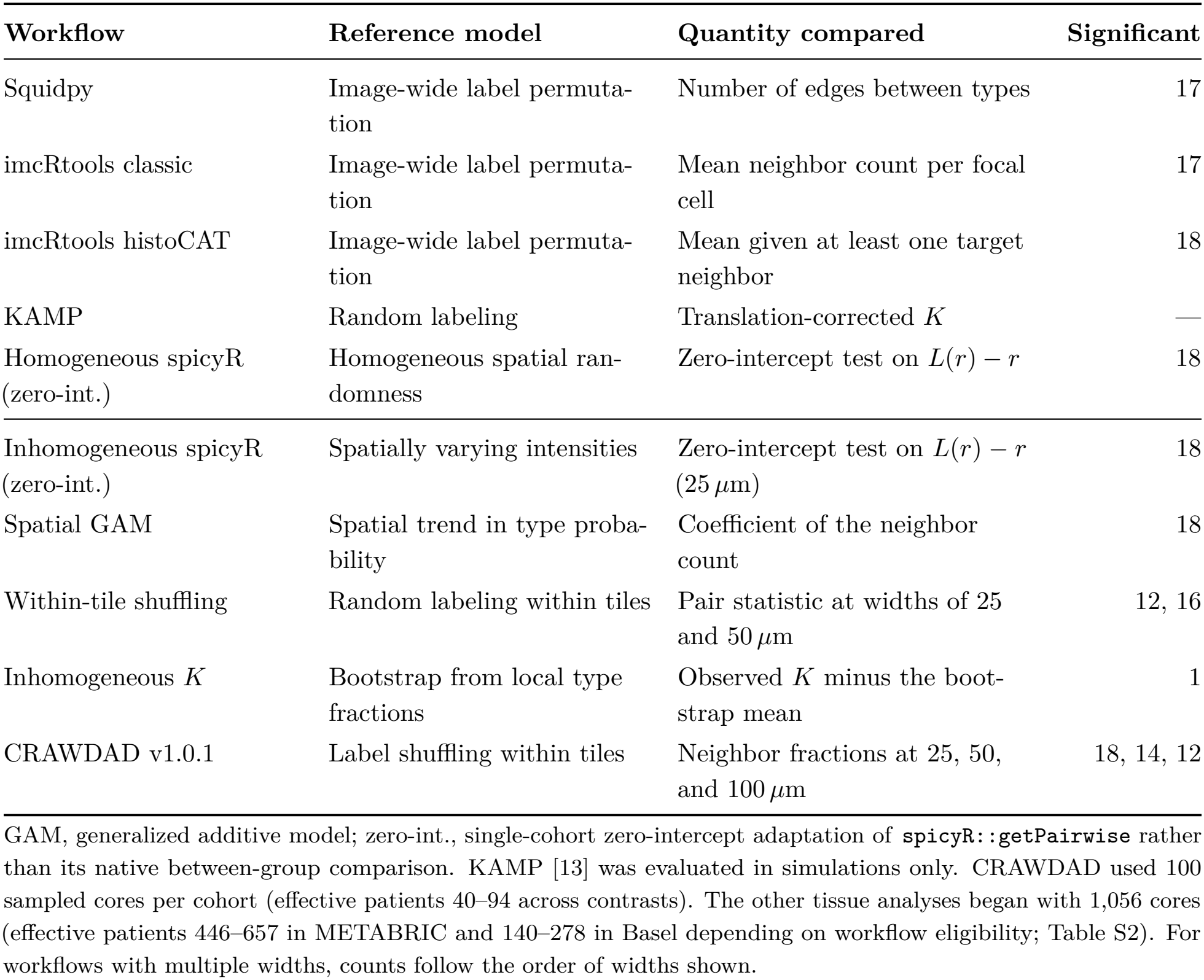
Ten workflows evaluated at a contact radius of 20 *µ*m. The final column gives the number of significant tissue contrasts out of 18 after Holm adjustment within each setting on each workflow’s eligible samples.

| **Workflow** | **Reference model** | **Quantity compared** | **Significant** |
|---|---|---|---|
| Squidpy | Image-wide label permuta-tion | Number of edges between types | 17 |
| imcRtools classic | Image-wide label permuta-tion | Mean neighbor count per focal cell | 17 |
| imcRtools histoCAT | Image-wide label permuta-tion | Mean given at least one target neighbor | 18 |
| KAMP | Random labeling | Translation-corrected *K* | — |
| Homogeneous spicyR (zero-int.) | Homogeneous spatial ran-domness | Zero-intercept test on *L*(*r*) − *r* | 18 |
| Inhomogeneous spicyR (zero-int.) | Spatially varying intensities | Zero-intercept test on *L*(*r*) − *r* (25 µm) | 18 |
| Spatial GAM | Spatial trend in type proba-bility | Coefficient of the neighbor count | 18 |
| Within-tile shuffling | Random labeling within tiles | Pair statistic at widths of 25 and 50 µm | 12, 16 |
| Inhomogeneous *K* | Bootstrap from local type fractions | Observed *K* minus the boot-strap mean | 1 |
| CRAWDAD v1.0.1 | Label shuffling within tiles | Neighbor fractions at 25, 50, and 100 µm | 18, 14, 12 |

GAM, generalized additive model; zero-int., single-cohort zero-intercept adaptation of spicyR::getPairwise rather than its native between-group comparison. KAMP [13] was evaluated in simulations only. CRAWDAD used 100 sampled cores per cohort (effective patients 40–94 across contrasts). The other tissue analyses began with 1,056 cores (effective patients 446–657 in METABRIC and 140–278 in Basel depending on workflow eligibility; Table S2). For workflows with multiple widths, counts follow the order of widths shown.

### 2.2 Simulations

Under conditional independence, we fixed cell positions and drew each cell’s type independently using the type probabilities at its location. Under global random labeling, all assignments with the observed type counts are equally likely. Spatial variation in the probabilities violates global random labeling even under conditional independence; high rejection rates for global procedures on heterogeneous backgrounds therefore measure sensitivity to spatially varying composition (estimand mismatch) rather than miscalibration under their own native null.

#### Single sections

Each section contained about 4,900 cells. The five primary backgrounds comprised a uniform type probability and four macro-structured heterogeneous backgrounds—a linear gradient, sharp peaks, smooth islands, and abrupt Voronoi steps—representing tissue-wide gradients, local maxima, domains, and compartment boundaries; Table S1B also reports two additional archived heterogeneous null backgrounds with full eight-setting coverage (a mild signed cosine-squared bump lattice and a 20 *µ*m-scale logistic transition boundary). On the uniform and island backgrounds, we introduced weak or strong same-type clustering using a centered autologistic model (Table S4A). For the eight primary single-section settings in Figure 2, we used inclusive upper-tail tests (*p ≤* 0.05) on 50 spatial patterns, with ten labelings per pattern for most workflows and one labeling (`draw 0`) per pattern for each imcRtools statistic. Table S4A also reports strict *p <* 0.05 thresholds, exact shared-draw rates across the 50 `draw 0` labelings, draw-subset sensitivity, and archived non-package comparators.

#### Simulated cohorts

We generated 100 cores from 80 patients with smooth composition gradients and either moderate or low target abundance. A separate design assigned one core with a curved tumor–stroma boundary to each of 40 patients. Six standard workflows—Squidpy, imcRtools classic, imcRtools histoCAT, zero-intercept homogeneous and inhomogeneous spicyR, and the spatial GAM— shared exported geometries and label matrices across matched cohort replicates (50 replicates per design, except 10 for imcRtools; exact shared-replicate sensitivity appears in Table S4B). On the 40-patient single-core-per-patient interface design, random-intercept variance is unidentifiable, so the adapted spicyR script reverts automatically to a one-sample *t*-test of patient means (Supplementary Methods). Separate archived 100-replicate cohort summaries for within-tile shuffling, inhomogeneous *K*, and exploratory sensitivity scores used an independent label stream and patient sums (Tables S1 and S4B). We assessed cross-type associations using two-sided tests at 0.05, and also report the fraction passing 0.05*/*18, the first threshold in a Holm procedure for 18 comparisons.

#### Rare cell types

With CRAWDAD v1.0.1 (commit `986a2ce, removeDups=TRUE`), we examined same-type focal–neighbor contacts under spatially uniform independent labeling without local interaction at focal cell fractions of 0.50 and 0.10 across 200 labelings (20 spatial patterns *×* 10 draws). In this implementation, neighborhoods are constructed around original focal cells and held fixed across shuffles; overlapping neighborhoods can cause observed and permuted counts to include different cells, and conditioning fixed 20 *µ*m buffers on original focal positions can break equality between observed and shuffled proportions even under uniform labeling. To isolate the counting-rule effect, we repeated the calculation on identical cell indices while holding observed buffers and permutations fixed across prespecified 3-, 10-, and 30-shuffle runs at 25 *µ*m, and evaluated shuffle-seed, rebuilt-buffer, disjoint-boundary, and exact-disk sensitivity in Table S5. For each focal–neighbor pair and labeling, we averaged *Z* across shuffles and applied CRAWDAD v1.0.1’s operational rounded two-sided Bonferroni cutoff (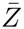 *≤ −*2.50 for negative rejections; Table S5). For comparison on the same rare-type uniform design, Table S1 reports standard within-tile shuffling under both its primary upper-tail 0.05 rule (500 labelings) and two-sided Bonferroni adjustment (*α* = 0.05*/*4) on the exact 200 overlapping labelings.

### 2.3 Breast cancer tissue cohorts

We analyzed imaging mass cytometry data from METABRIC [2] and Basel [1]. A minimum of 300 cells per core left 724 cores from 657 patients in METABRIC and 332 cores from 278 patients in Basel. For analyses restricted to non-epithelial cells we required at least 150 such cells, leaving 698 cores from 636 patients and 331 cores from 277 patients, respectively. The non-epithelial population includes immune and stromal cells. In the harmonized benchmark tables derived from these public cohorts, METABRIC distinguishes CD8 T cells and fibroblasts, whereas Basel uses broader T-cell and stromal categories.

We tested 11 cell-type pairs across the two cohorts using all cells. Seven comparisons involved two non-epithelial types and could also be made after excluding epithelial cells. We adjusted the 18 two-sided *p*-values within each setting using the Holm procedure [21]. For spicyR we fitted an intercept with a patient random effect to the `getPairwise` core statistics (reverting to a patient-mean *t*-test if the mixed fit failed). For other workflows we averaged core scores within each patient and tested whether the mean across patients was zero. Undefined or low-support core scores were set to zero, including zero-contact cores where the histoCAT conditional mean is undefined (Supplementary Methods).

To compare reference populations on the same sample, we repeated the fibroblast–CD8 T-cell analysis across seven workflow settings on the exact intersection of 698 eligible METABRIC cores, logging per-core GAM support status and evaluating tile-origin and grid-phase sensitivity (Table S6A). To compare shuffle widths, we sampled 100 cores per cohort for CRAWDAD and retained cores with finite T-cell–epithelial scores at all three widths. For the counting-rule comparison, we required finite scores under both rules for a given shuffle and pair direction, and evaluated orientation, shuffle-seed, boundary, and exact-disk sensitivity separately in Table S6B–C. We treat the matched comparisons as descriptive; multiplicity-adjusted tests use the original eligible samples (Tables S2 and S6).

## 3 Results

### 3.1 Background composition and local dependence

On a uniform background, Squidpy rejected in 4.8% of labelings without interaction and 33.2% with weak clustering (Figure 2). On smooth islands it rejected every labeling in both settings. A global shuffle breaks up the islands, so the resulting excess of same-type contacts provides evidence against global random labeling even when the generating model contains no local interaction. Across the four primary macro-structured heterogeneous backgrounds without interaction, image-wide permutations rejected in 52–100% of labelings (e.g., 52.0% for Squidpy, 54.0% for imcRtools classic, and 60.0% for imcRtools histoCAT on sharp peaks, rising to 100% on linear gradients, smooth islands, and abrupt steps; Table S1A). On the two additional archived heterogeneous null backgrounds in Table S1B, global permutations rejected in 100% of labelings across the 20 *µ*m-scale logistic transition boundary and in 12.0–14.4% on the mild signed bump lattice.

Across the eight primary single-section settings on a uniform background, weak-clustering detection under inclusive *p ≤* 0.05 tests ranged from 18.6% for 25 *µ*m tiles to 49.0% for the spatial generalized additive model (GAM), with respective null rates of 4.8% and 6.4% (Figure 2; under strict *p <* 0.05, discrete permutation ties lowered imcRtools histoCAT from 20.0% to 16.0% and 25 *µ*m tiles to 16.6%, yielding 16.0%–49.0%, Table S4A). Exact rankings among closely spaced workflows varied across smaller draw subsets and threshold conventions, whereas the full-sample contrast between global and local workflows persisted (Table S4A). Sensitivity to background structure also varied sharply within a workflow: the GAM rejected in 5.4% of labelings along a linear gradient and 86.4% at abrupt boundaries, where narrowing tiles from 50 to 25 *µ*m lowered rejection from 76.0% to 12.8%. On the rare-type uniform independent labeling design (*p* = 0.10), standard within-tile shuffling remained approximately calibrated at 4.2% for both 25 and 50 *µ*m widths under upper-tail 0.05 tests across 500 labelings (21/500), and rejected in 0/200 (25 *µ*m) and 4/200 (50 *µ*m) on the exact 200 CRAWDAD-overlapping labelings under two-sided Bonferroni adjustment (Table S1).

At the simulated curved tumor–stroma boundary, all six cohort-evaluated standard workflows— Squidpy, both imcRtools statistics, zero-intercept homogeneous and inhomogeneous spicyR (via the patient-mean *t*-test fallback on one core per patient), and the spatial GAM—rejected in 100% of cohorts (Table S1). With smooth gradients and moderate target abundance without local interaction, those six workflows rejected at the 0.05 level in 10–82% of replicates (36% for zero-intercept homogeneous spicyR and 82% for inhomogeneous spicyR; 12% and 40% at 0.05*/*18) and rejected in 100% of replicates under the cross-type disk alternative (Tables S1 and S4B). Close null-rate rankings among workflows varied across smaller shared-replicate subsets (e.g., Squidpy 20% vs. GAM 30% on the ten shared replicates, reversing their 50-replicate rates of 30% vs. 24%; Table S4B). In the separate archived 100-replicate cohort comparison (Table S4B), inhomogeneous *K* rejected slightly less often under the disk alternative (58%) than under its smooth-gradient null (63%).

### 3.2 Reference population on the same cores

The number of significant tissue contrasts ranged from one for inhomogeneous *K* to all 18 for imcRtools histoCAT, both zero-intercept spicyR models, the spatial GAM, and CRAWDAD at 25 *µ*m (Table 1). These counts cannot measure accuracy because the true associations in tissue are unknown, and effective patient denominators differed across workflows (Table S2).

For fibroblasts and CD8 T cells on each workflow’s original eligible samples (Table S2), separate patient-level one-sample two-sided *t*-tests against zero were Holm-adjusted across the 18-contrast family (11 all-cell and 7 non-epithelial contrasts). Both opposite-signed endpoints—enrichment relative to all cells (*H*_0_ : *µ*_all_ = 0) and depletion relative to non-epithelial cells (*H*_0_ : *µ*_non-epi_ = 0)— were individually significant after 18-contrast Holm adjustment (all Holm *p ≤* 0.017; maximum 0.0165 for 50 *µ*m tile shuffling) in four workflow settings representing three distinct workflow families: global edge/neighbor permutation (Squidpy and imcRtools classic, which correlate at *r* = 0.99995 across the 18 tissue contrasts), the spatial GAM, and 50 *µ*m tile shuffling (cross-family contrast correlations *r* = 0.966–0.972). Descriptive unadjusted follow-up tests on the exact intersection of 698 METABRIC cores (636 patients) confirmed opposite-signed patient statistics in five of seven settings, including all four Holm-significant settings at unadjusted *p <* 0.005 (Figure 3a; Table S6A): Squidpy shifted from *t* = 14.32 to *−*8.17 (233 of 636 individual patients shifting positive to negative and 9 shifting negative to positive, 242 total sign reversals), imcRtools classic from *t* = 14.26 to *−*8.20, the spatial GAM from *t* = 16.75 to *−*10.73 (0 fitting errors across 1,324 fitted models and 72 prescreened low-support evaluations), and 50 *µ*m tile shuffling from *t* = 15.66 to *−*2.88 (*p* = 0.0041). By contrast, 25 *µ*m non-epithelial tile statistics were compatible with zero (*t* = 11.99 to *−*0.96, *p* = 0.337) and directionally unresolved across grid-phase and permutation-seed perturbations, whereas 50 *µ*m tiles remained negative across fixed-origin, grid-phase, and seed checks (Table S6A).

The two imcRtools statistics illustrate a second choice. The classic statistic averages over all fibroblasts and changed from *t* = 14.26 to *−*8.20. The histoCAT statistic conditions on a fibroblast having at least one CD8 T-cell neighbor and remained positive under both reference populations (*t* = 18.22 and 14.14 when setting undefined empty-support scores on 36 zero-contact cores to zero; sensitivity to unguarded standardization and empty-core exclusion appears in Table S6A).

### 3.3 Shuffle width at a fixed contact radius

For T cells and epithelium, widening the CRAWDAD shuffle tiles from 25 to 50 *µ*m reversed the pooled patient-level sign in both cohorts (Figure 3b). On cores retained at all widths, *t* changed from 3.05 to *−*6.03 in METABRIC and from 8.79 to *−*8.57 in Basel, remaining strongly negative at 100 *µ*m.

At the narrowest 25 *µ*m width, both score magnitudes and sign stability depended on counting rules, pair orientation, and shuffle realization. When both counting rules were restricted to identical jointly finite orientation–shuffle combinations, matching counted cell indices attenuated *t* from 3.01 to 0.24 in METABRIC and from 8.79 to 4.52 in Basel, while leaving the 50 and 100 *µ*m statistics strongly negative (Table S6B). On complete METABRIC cores, the positive 25 *µ*m original sign arose from T-cell-centered buffers (*t* = 5.46) rather than epithelial-centered buffers (*t* = *−*0.05; Basel was positive in both orientations, Table S6C), and matched METABRIC 25 *µ*m statistics crossed zero under subset, orientation, and shuffle-seed perturbations; by contrast, both counting rules stayed strongly negative at 50 and 100 *µ*m across all orientation, shuffle-seed, disjoint-boundary, and exact-disk checks in both cohorts (Table S6B).

In uniform-background simulations at 25 *µ*m, CRAWDAD v1.0.1 rejected in 0 of 200 labelings with equally abundant cell types (*p* = 0.50) and in 200 of 200 labelings with a rare focal type (*p* = 0.10) under the 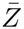 *≤ −*2.50 two-sided Bonferroni rule (Table S5; under the original rule at 50 and 100 *µ*m, rare-null rejections dropped to 27/200 and 0/200). Under the archived shuffle seeds (1–3), matching counted cell indices shifted the rare-type mean *Z* toward zero (from *−*4.18 to *−*3.68 with three shuffles; matched means *−*3.68 to *−*3.91 across 3, 10, and 30 shuffles), yet all 200 of 200 uniform null labelings still crossed 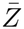 *≤ −*2.50 under both rules. Even with positive same-type interaction (*γ* = 0.20), 198 of 200 labelings crossed the negative cutoff under the prespecified three-shuffle original rule and 184 of 200 under matched indices. Across alternative shuffle seeds, the direction of the small index-matching shift could reverse, yet severe rare-null overrejection persisted throughout (Table S5).

## 4 Discussion

Three distinct workflow families—global permutation (Squidpy and imcRtools classic, *r* = 0.99995), the spatial GAM, and 50 *µ*m tile shuffling (cross-family *r* = 0.966–0.972)—agreed on fibroblast–CD8 T-cell enrichment across whole cores and on depletion among non-epithelial cells in those identical cores. The underlying distinction between random labeling and population independence is classical in point-process theory [4, 5]; enrichment relative to all cells and enrichment relative to non-epithelial cells answer distinct biological questions, so neither sign is inherently wrong. Our contribution is to quantify how often modern imaging cytometry workflows conflate composition and local interaction and to show that changing the reference population reverses the reported sign across hundreds of patients unless reporting standards make that choice explicit (Box 1). Moreover, because the non-epithelial population comprises several immune and stromal subsets, the stromal deficit alone cannot establish direct repulsion between fibroblasts and CD8 T cells, and cohort-level reversals summarize mean patient statistics rather than universal per-patient flips.

A spatial scale has two roles in a shuffle analysis. The contact radius specifies which pairs count, while the tile width determines which local differences in abundance survive the shuffle [14]. Our CRAWDAD v1.0.1 audit separates two distinct behaviors at the 25 *µ*m width. First, the asymmetric overlap counting rule altered score magnitudes, lowering the METABRIC T-cell–epithelial *t* from 3.01 to 0.24 (though the METABRIC narrow-width positive sign itself depended on T-cell-centered buffers and shuffle realization, whereas 50 *µ*m statistics remained stably negative) and shifting rare-type scores in a seed-dependent manner. Second, matching the counted cell indices did not remove extreme negative rejection under spatially uniform independent labeling with no imposed interaction: all 200 of 200 labelings still crossed 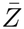 *≤ −*2.50 across prespecified 3-, 10-, and 30-shuffle runs, whereas standard within-tile shuffling rejected in 4.2% (21/500, upper-tail 0.05) across 500 labelings and in 0/200 (25 *µ*m) or 4/200 (50 *µ*m) under two-sided Bonferroni adjustment on the exact 200 overlapping labelings. Because CRAWDAD v1.0.1 keeps focal buffers anchored to the observed focal cell locations across permutations, label-dependent buffer selection is a key driver; rebuilding focal buffers after relabeling moved the rare-null mean *Z* from *−*3.68 to *−*0.001 (0/200 rejections; Table S5), while the positive-interaction (*γ* = 0.20) rebuilt mean was +0.46 with 0/200 two-sided rejections, underscoring that zero null rejections does not establish nominal calibration or adequate power for a replacement procedure. These findings apply specifically to CRAWDAD v1.0.1 (commit `986a2ce`); users of later releases can rerun the archived replay script to check whether the behavior persists.

An exploratory local-composition sensitivity analysis in Supporting Information Note S1, Table S3, and Figure S1 further illustrates how immune–epithelial association estimates change under smoothness bounds and local conditioning. Locally adjusted T-cell slopes near epithelium attenuated sharply relative to pooled regressions in both cohorts (*−*0.60 to *−*0.067 percentage points in METABRIC and *−*1.14 to *−*0.125 in Basel under the base smoother), but nominal Holm-adjusted zero-association tests and constant-share equivalence tests depended materially on the smoothing neighborhood specification (Table S3B) and remained unresolved at tissue-measured composition gradients. We therefore treat those sensitivity calculations strictly as descriptive supplementary illustrations rather than primary benchmark workflows.

We studied one contact radius (20 *µ*m) in two breast cancer IMC tissue microarray cohorts, so magnitudes may differ at other radii, on whole-slide sections, or on other spatial platforms (e.g., CODEX or MIBI). The ten workflows were evaluated across complementary experimental subsets dictated by each method’s input structure and runtime, with smaller replicate budgets for imcRtools (50 single-section and 10 cohort replicates) and CRAWDAD tissue checks (3 shuffles on 100 sampled cores). In addition, our zero-intercept adaptation of `spicyR::getPairwise` evaluates single-cohort spatial summaries (reverting to a patient-mean *t*-test on the one-core-per-patient interface design) and does not assess spicyR’s native between-group differential test, which may partially cancel shared compositional structure. When two reference populations or spatial scales are scientifically plausible, we recommend reporting both results on identical eligible cores alongside explicit workflow specifications (Box 1).

### Box 1. Reporting a colocalization analysis

**Contact**. Name the focal and neighboring types, define the distance or graph rule, and state how self-contacts are handled.

**reference population**. Give the eligible cell types, tissue regions, and effective numbers of cores and patients per contrast.

**Null model**. Specify what is held fixed, the shuffle width or smoothing bandwidth, and the number of permutations.

**Inference**. Report the statistic, software version/commit, how cores are combined, any zero-intercept adaptation, screening, or fallback branch, the test direction, and the family of comparisons.

**Sensitivity**. State whether the direction persists under alternative reference populations, pair orientations, or spatial scales on the same cores.

## Author Contributions

Yoolkyu Park and Hungi Jung contributed equally to conceptualization, methodology, software, validation, formal analysis, visualization, writing the original draft, and review and editing.

## Conflict of Interest

The authors declare no conflict of interest.

## Funding

This research received no specific grant from any funding agency in the public, commercial, or not-for-profit sectors.

## Data Availability Statement

The publicly available METABRIC and Basel breast cancer imaging mass cytometry cohorts are archived at Zenodo (10.5281/zenodo.5850952 and 10.5281/zenodo.3518284, respectively). Original benchmark data and scripts are archived at Zenodo (10.5281/zenodo.24913235). Complete matched-core scripts, per-labeling and per-replicate simulation records, CRAWDAD v1.0.1 replay scripts, counterfactual sensitivity checks, numerical audit scripts, and figure code are provided in the accompanying Supplementary Code archive.

## Supporting Information

Additional supporting information accompanies this article in the Supporting Information PDF and Supplementary Code archive: Supplementary Methods; Supplementary Tables S1–S6 (null rejection proportions including rare-type tile rates, full-sample tissue results, exploratory locally adjusted conditional slopes with smoothing-variant sensitivity, paired null-versus-alternative rates with shared-draw and shared-replicate panels, CRAWDAD v1.0.1 counting-rule and seed-sensitivity replay, and matched-core comparisons with orientation and grid-phase checks); Supplementary Note S1 (exploratory sensitivity to spatial variation); and Supplementary Figure S1 (gradient multipliers and conditional slopes).

## Notes

https://doi.org/10.5281/zenodo.24913235

https://doi.org/10.5281/zenodo.5850952

https://doi.org/10.5281/zenodo.3518284

### Competing Interest Statement

The authors have declared no competing interest.

### Summary of Updates

Substantially revised the manuscript (now titled "Benchmarking spatial cell-type colocalization under heterogeneous tissue composition") to focus on four core practitioner-facing benchmark contributions and complete end-to-end reproducibility: 1. Paired composition-only null and clustering-detection benchmarks across single sections and multi-patient cohorts (including zero-intercept homogeneous and inhomogeneous spicyR, shared-draw and shared-replicate sensitivity analyses, and archived comparator checks). 2. Matched-core METABRIC reference-population analysis on the exact intersection of 698 cores (636 patients), distinguishing multiplicity-adjusted original-sample Holm tests from descriptive common-core confirmations, with fixed-origin, grid-phase, seed, histoCAT support, and fail-loud GAM fit diagnostics. 3. Expanded CRAWDAD v1.0.1 (commit 986a2ce) audit separating orientation, shuffle-seed, non-bijective boundary, and polygon-vs-disk sensitivity from the persistent 200/200 rare-cell uniform-null negative rejection, plus controlled moving-buffer counterfactual replay (0/200 under rebuilt focal buffers). 4. Streamlined the Abstract and main text around an actionable Box 1 reporting standard, demoting the exploratory local-composition and conditional-slope analyses (with all smoothing variants and leave-one-patient-out checks) to Supporting Information, and bundling a self-contained reproducible code and data archive.

