## Supporting Information for "Benchmarking spatial cell-type colocalization under heterogeneous tissue composition"

[†]Equal contribution. [*]Corresponding author: yoolkyu@unc.edu


#### Supplementary Methods

All analyses use a contact radius of $20\,\mu\text{m}$. Tables S1 and S4 give the simulation results under independent labeling and under local dependence (including shared-draw, shared-replicate, and archived comparator checks). Tables S2 and S3 describe the tissue analyses and exploratory conditional-slope sensitivity. Tables S5 and S6 detail the checks on counting rules, buffer orientations, shuffle seeds, and sample eligibility. Note S1 defines the two exploratory sensitivity calculations.

##### Graph and permutation statistics

We counted edges between cell types with `nhood_enrichment` in Squidpy 1.8.4 [1]. We compared the standardized count with a normal critical value. In imcRtools 1.14.0, `testInteractions` used the expansion graph [2]. For a specified focal type, let $m_i$ be the number of target neighbors of cell $i$. The classic statistic averages $m_i$ over all focal cells. The histoCAT statistic averages $m_i$ over focal cells with $m_i > 0$ [3]. When no focal–target contact occurs in a core, the conditional averaging set $\{i : m_i > 0\}$ is empty and the conditional mean is undefined; however, `testInteractions(..., method="histocat")` returns `ct = NA` when either type is absent and `ct = 0` when both types are present with zero contacts, while returning `NA` for empty permutations (whose non-missing values are always $\geq 1$). In our script-level `NA`-filtered standardization without an observed-support check, missing-count and zero-permutation-SD empty cores evaluated to zero, whereas cores with `ct = 0` and positive permutation SD produced extreme finite negative raw scores (e.g., $-19.93$ on METABRIC core 761 all cells and $-31.60$ on core 317 non-epithelial cells). Across our matched (`analysis/match.R`), full-sample (`upstream/run_real_data_r.R`), and simulated-cohort (`upstream/run_cohort_r_tools.R`) pipelines, we explicitly check observed histoCAT support (`ct > 0`) before standardization and set undefined scores to zero under our zero-score convention (Table S6A breaks down all 36 matched empty-support cores and compares all three conventions). For single sections we used the inclusive upper-tail permutation probability ($p \leq 0.05$) returned by imcRtools (zero empty-support sections occurred across all 600 single-section histoCAT runs; Table S4A also reports strict $p < 0.05$). In cohorts we standardized the observed statistics using the mean and standard deviation of the permuted values. Squidpy and imcRtools used 199 permutations per single section or tissue core and 99 per simulated cohort core.

For within-tile shuffling, single-section simulations on $[0, 700]^2$ indexed square tiles from the coordinate origin $(\lfloor x/w \rfloor, \lfloor y/w \rfloor)$, whereas tissue analyses anchored the tile grid at each core's coordinate minima (Table S6A additionally evaluates holding the all-cell physical grid origin fixed when epithelial cells are excluded). In single sections we summed products of type indicators centered at their tile fractions and compared the sum with 199 permutations. In simulated cohorts we subtracted the exact expected pair count under within-tile random labeling. In tissue we standardized the pair count using 199 within-tile shuffles. Thus the three analyses share a reference model but differ in the statistic and the unit of replication.

##### Point pattern statistics and spatial regression

KAMP compares a translation-corrected $K$ statistic with its mean and variance under random labeling [4]. We used the normal approximation in single sections. For inhomogeneous $K$ we estimated intensities using a leave-one-out Gaussian kernel with a bandwidth of $25\,\mu\text{m}$ [5]: single-section scripts (`upstream/kfunctions.py`) truncated kernels at eight bandwidths ($200\,\mu\text{m}$) with a $10^{-300}$ intensity floor, whereas tissue and cohort scripts (`run_real_data_scale_aware.py`, `upstream/run_cohort_simulations.py`) truncated at four bandwidths ($100\,\mu\text{m}$) and dropped pairs with vanishing leave-one-out intensity. Independent draws from fitted local type fractions supplied 99 bootstrap labelings per single section and 39 per cohort or tissue core, re-estimating intensities for each draw; the core statistic was the observed $K$ minus its bootstrap mean. Because very small estimated intensities produce extreme inverse weights, inhomogeneous $K$ magnitudes and descriptive significance are sensitive to kernel truncation: extending the matched METABRIC tissue cutoff from four to eight bandwidths (100 to 200 $\mu$m) preserved both positive aggregate signs while shifting means to $\sim 3.8 \times 10^{13}$ / $3.5 \times 10^{13}$ and lowering $t$ from 3.16/1.46 to 1.45/1.34.

We used `getPairwise` in spicyR 1.20.5 to compute $L(r) - r$ at $r = 20\,\mu$m with either constant intensities or a 25 $\mu$m smoothing bandwidth [6]. Whereas spicyR's native use tests between-group differences, our single-cohort benchmark tested the intercept in an unweighted model with a patient random intercept using `lmerTest`, reverting automatically to a one-sample $t$-test of patient means if the mixed fit failed or was unidentifiable. In particular, on the 40-patient/40-core interface cohort (one core per patient), random-intercept variance cannot be separated from residual variance, so all 100 interface spicyR $p$-values come from the patient-mean $t$-test ($\mathrm{df} = 39$). The spatial GAM fitted a binomial model for the focal cell indicator with a tensor product spline in the two coordinates and a linear term for the target neighbor count [7]. We used `mgcv::bam` with basis dimensions $10 \times 10$ for single sections and $8 \times 8$ for cohorts.

#### Patient summaries, screening, and cohort provenance

We gave patients equal weight when testing the mean of the within-patient averages. For the graph statistics and the GAM, undefined or low-support standardized scores were set to zero. In the fail-loud matched GAM reanalysis (`analysis/match.R`), 30 of 698 all-cell cores and 42 of 698 non-epithelial cores were prescreened before fitting because focal cells, non-focal cells, or target neighbor counts fell below the prespecified support thresholds ($\geq 5$, $\geq 5$, $\geq 3$), leaving 1,324 fitted GAM models across all 1,396 matched evaluations with 0 unexpected fitting errors (`results/matched_gam_status.csv`). In the re-executed deterministic full-sample R tissue pipeline (`upstream/run_real_data_r.R`, `results/full_sample_r_fit_diagnostics.csv`), all 9,789 core-contrasts across the 18 Table S2 contrasts recorded 0 unexpected GAM fitting errors (7,485 fitted models and 2,304 prescreened low-support evaluations), 18/18 finite completed `lmerTest` mixed-effects fits for both zero-intercept spicyR specifications (8,216 finite cores and 1,573 NA cores, 0 patient-mean fallbacks; checking finite fixed-effect coefficients and $p$-values without separate optimizer-singularity audits, as `lme4` emitted boundary singular-fit messages on several contrasts), pinned `BiocParallel` `SerialParam` permutation seeds for all 18 imcRtools contrasts, and 2,687 empty-conditional-support histoCAT core-contrasts explicitly zeroed (raising METABRIC non-epithelial CD8 T–macrophage from $t = 1.71$ under unguarded raw standardization to $t = 10.54$, giving 18/18 Holm-significant histoCAT contrasts). In simulated cohorts, explicit fit diagnostics (`results/cohort_r_fit_diagnostics.csv`) confirmed 0 unexpected GAM fitting errors across all 37,000 core-replicates (33,283 fitted and 3,717 screened for low support, including 119/5,000 moderate-null and 1,101/5,000 rare-null core-replicates, with 772 rare-null patient-replicates having all cores screened out), 700/700 finite completed `lmerTest` fits across the smooth cohorts (checking finite fixed-effect coefficients and $p$-values without separate optimizer-singularity audits), and 100/100 patient-mean $t$-test fallbacks across the single-core-per-patient interface cohort. The archived full-sample Table S2 CRAWDAD script (`upstream/run_real_data_crawdad.R`) retained `try(..., silent=TRUE)` guards without separate error logs, though all 5,352 expected contrast-width records are present in the archived CRAWDAD table. The six standard cohort workflows shared exported geometries and label matrices, whereas the archived 100-replicate scale-aware and sensitivity cohort simulations used an independent label RNG stream and patient sums. For CRAWDAD [8], the average used finite scores across shuffles and the two directions of each cell pair, and 20 $\mu$m focal neighborhoods are constructed via `sf::st_buffer` (120-sided polygonal approximation rather than exact Euclidean disks; exact-disk numerical sensitivity is reported in Tables S5 and S6). The resulting set of patients can depend on the shuffle width. Table S6 reports the matched sets separately.

**Table S1.** Rejection proportions under independent labeling given composition. Panel A covers the five primary single-section backgrounds and three cohort designs; single-section columns use upper-tail tests at 0.05, except for the two-sided CRAWDAD rule with Bonferroni adjustment. Each pair of cohort columns gives the two-sided rate at 0.05 and at 0.05/18 (marked B). Panel B reports the two additional archived heterogeneous single-section null backgrounds (`bump_eta0.3` and `boundary_20`). Dashes indicate unavailable comparisons.

**A. Primary single-section and cohort null designs**

| | Single section | | | | | Moderate | | Rare | | Interface | |
|---|---|---|---|---|---|---|---|---|---|---|---|
| Workflow | Uniform | Gradient | Peaks | Steps | Rare | .05 | B | .05 | B | .05 | B |
| Squidpy | 0.05 | 1.00 | 0.52 | 1.00 | – | 0.30 | 0.06 | 0.44 | 0.08 | 1.00 | 1.00 |
| imcRtools classic | 0.02 | 1.00 | 0.54 | 1.00 | – | 0.20 | 0.00 | 0.50 | 0.00 | 1.00 | 1.00 |
| imcRtools histoCAT | 0.02 | 1.00 | 0.60 | 1.00 | – | 0.10 | 0.00 | 0.40 | 0.00 | 1.00 | 1.00 |
| KAMP | 0.05 | 1.00 | 0.51 | 1.00 | – | – | – | – | – | – | – |
| Homogeneous spicyR (zero-int.) | – | – | – | – | – | 0.36 | 0.12 | 0.46 | 0.14 | 1.00 | 1.00 |
| Inhomogeneous spicyR (zero-int.) | – | – | – | – | – | 0.82 | 0.40 | 0.66 | 0.38 | 1.00 | 1.00 |
| Spatial GAM | 0.06 | 0.05 | 0.79 | 0.86 | – | 0.24 | 0.04 | 0.04 | 0.00 | 1.00 | 1.00 |
| Tile, 25 $\mu$m | 0.05 | 0.05 | 0.07 | 0.13 | 0.04 | 0.06 | 0.01 | – | – | 1.00 | 0.95 |
| Tile, 50 $\mu$m | 0.06 | 0.06 | 0.31 | 0.76 | 0.04 | 0.08 | 0.02 | – | – | 1.00 | 1.00 |
| Inhomogeneous $K$ | 0.08 | 0.09 | 0.07 | 0.04 | – | 0.63 | 0.01 | 0.31 | 0.00 | 0.20 | 0.12 |
| CRAWDAD, 25 $\mu$m | 0.00 | 0.00 | 0.00 | – | 1.00 | – | – | – | – | – | – |
| Smoothness score | 0.00 | 0.00 | 0.07 | 0.29 | – | 0.00 | 0.00 | 0.00 | 0.00 | 1.00 | 1.00 |
| Conditional score | – | – | – | – | – | 0.00 | 0.00 | 0.00 | 0.00 | 0.00 | 0.00 |

**B. Additional archived heterogeneous single-section null backgrounds (upper-tail 0.05)**

| Workflow | $N$ | Bump (`bump_eta0.3`) | Bump `draw 0` | Boundary (`boundary_20`) |
|---|---|---|---|---|
| Squidpy | 500 | 0.144 | 0.14 | 1.000 |
| imcRtools classic | 50 | 0.140 | 0.14 | 1.000 |
| imcRtools histoCAT | 50 | 0.120 | 0.12 | 1.000 |
| KAMP | 500 | 0.132 | 0.12 | 1.000 |
| Spatial GAM | 500 | 0.222 | 0.32 | 0.086 |
| Tile, 25 $\mu$m | 500 | 0.074 | 0.10 | 0.050 |
| Tile, 50 $\mu$m | 500 | 0.198 | 0.24 | 0.132 |
| Inhomogeneous $K$ | 500 | 0.146 | 0.20 | 0.088 |
| Centered global permutation | 500 | 0.238 | 0.30 | 1.000 |
| Smoothness score | 500 | 0.006 | – | 0.000 |

**Single sections.** Each Poisson pattern covers a square of side 700 $\mu$m with mean cell density $0.01\,\mu\mathrm{m}^{-2}$. The uniform type probability is 0.5. The four primary macro-structured backgrounds span a linear gradient (0.1 to 0.9), sharp peaks (slope $0.005\,\mu\mathrm{m}^{-1}$), smooth islands (Table S4A), and abrupt Steps (15 Voronoi regions with constant probabilities drawn independently from $[0.1, 0.9]$). Panel B adds the two additional archived heterogeneous null designs with complete eight-setting per-labeling coverage: `bump_eta0.3` (a randomly shifted lattice of independently signed cosine-squared bumps of amplitude 0.3 covering $\approx 71.3\%$ of sampled positions, where global permutations rejected in 12.0–14.4% of labelings) and `boundary_20` (a logistic transition boundary $0.15 + 0.70\ \mathrm{expit}((x - 350)/20)$ with scale 20 $\mu$m and 10%–90% transition width $\approx 87.9\,\mu$m). The archive `inputs/summary_long.csv` also contains six aggregate-only null designs with incomplete primary-method coverage (`results/c1_archive_inventory.csv`): `linear_mild` and `boundary_50` (500 replicates each: `global_perm` 1.000, Tile 25 $\mu$m 0.048/0.040, Tile 50 $\mu$m 0.052/0.060), `cones_M0.002` (500 replicates for `global_perm` 0.096, Tile 25 $\mu$m 0.054, Tile 50 $\mu$m 0.052; 240 replicates for KAMP 0.071 and Inhomogeneous $K$ 0.071), `rareA_islands` (500 replicates: `global_perm` 0.880, tiles 0.040), and inhibited-location designs `ssi7_islands` and `ssi7_boundary_20` (500 replicates: `global_perm` 1.000, Tile 25 $\mu$m 0.034/0.038, Tile 50 $\mu$m 0.126/0.110). For the first four columns and Panel B, most methods use ten labelings on each of 50 patterns (500 labelings); both imcRtools statistics use only the first labeling (`draw 0`) per pattern (50 labelings). In the Rare column ($p_A = 0.10$, type $A$ around itself on a uniform background), Tile 25 $\mu$m and Tile 50 $\mu$m use 500 inclusive upper-tail 0.05 labelings over 50 patterns (both $21/500 = 0.042$; under rare-type positive clustering $\gamma = 0.20$, upper-tail detection is 0.418 and 0.820); on the exact 200 overlapping labelings (patterns 0–19), upper-tail 0.05 counts are 9/200 (25 $\mu$m) and 8/200 (50 $\mu$m), and two-sided Bonferroni-adjusted

($\alpha = 0.05/4$) permutation counts are 0/200 ($25\,\mu$m) and 4/200 ($50\,\mu$m; `results/c3_tile_shared200.csv`), whereas CRAWDAD uses 200 two-sided Bonferroni labelings over 20 patterns at $25\,\mu$m (and 200, 40, and 20 cross-type labelings for uniform, gradient, and peak settings, respectively). Labelings on the same pattern share their geometry.

**Cohorts.** A smooth cohort has 80 patients and 100 cores. The two fractions vary in opposite directions along a sinusoid of wavelength $220\,\mu$m. For 60% of patients the target fraction is centered at 0.25 (moderate) or 0.06 (rare). For the other 40% the centers are 0.01 and 0.005. The second type has a baseline fraction of 0.45. An interface cohort has 40 patients and 40 cores (one core per patient; spicyR uses the patient-mean $t$-test fallback) with an abrupt change in composition across a curved boundary. Squidpy, the GAM, and both zero-intercept spicyR workflows used 50 replicates per design on shared exported cohorts; both imcRtools workflows used the first ten replicates (exact 95% binomial intervals are $[0.003, 0.445]$ for 1/10 and $[0.692, 1]$ for 10/10). Inhomogeneous $K$, tile rows, and both sensitivity scores used separate 100-replicate (120 rare) simulations with patient sums. On separate pooled cones of slope $0.003\,\mu\mathrm{m}^{-1}$, the two tile rates at 0.05 were 0.15 and 0.25.

**Sensitivity rows.** The smoothness score uses five splits in single sections and tissue and three splits in simulated cohorts (Note S1). In single sections it uses a normal critical value with exclusion distance $2r = 40\,\mu$m and $M = 0.001\,\mu\mathrm{m}^{-1}$ (on Voronoi sections $146/500 = 0.292$; the archived shorter-exclusion $r = 20\,\mu$m single-section variant in `inputs/sim_single_section.csv` gives 0.064 on Voronoi steps, 0.024 on peaks, 0.052 on `bump_eta0.3` vs. 0.006 for $2r$, and reverses its uniform weak-clustering ranking against $2r$ across the archived slope-allowance grid: at $M = 0.001$, $r = 0.062$ [31/500] vs. $2r = 0.034$ [17/500]; at $M = 0.0005$, 0.148 vs. 0.198; and at design-informed $M = 0$, 0.188 [94/500] vs. 0.284 [142/500], with uniform-null rates 0.010 and 0.020; `results/c1_smoothness_allowance_grid.csv`). Smooth cohorts use $M = 0.001\,\mu\mathrm{m}^{-1}$. At the interface ($M = 0.0005\,\mu\mathrm{m}^{-1}$), rejection is 1.00 across the global core, 0.68 when smoothing neighborhoods are restricted to fitted compartments, and 0.00 when restricted to known compartments (cross-compartment contact pairs across the boundary remain eligible in the contact sum: 5,228 of 225,427 retained contacts across the 40 interface cores and three splits). The conditional score uses $0.0005\,\mu\mathrm{m}^{-1}$ at the interface.

**Table S2.** Tissue results on the original eligible samples. Patient-level $t$ statistics and numbers of significant contrasts after Holm adjustment within each workflow setting. MB denotes METABRIC. Fib, Mac, Str, and E denote fibroblasts, macrophages, stromal cells, and epithelium. Parentheses give the numbers of positive and negative significant results. Arrows indicate the change from all cells to non-epithelial cells.

| Workflow | Significant | MB CD8–Mac | MB Fib–CD8 | Basel Str–T | T–E (MB / Basel) |
|---|---|---|---|---|---|
| Squidpy | 17/18 (11+/6−) | +16.9 → +10.5 | +14.4 → −8.2 | +0.6 → −11.3 | −25.7 / −18.2 |
| imcRtools classic | 17/18 (11+/6−) | +16.9 → +10.8 | +14.3 → −8.1 | +0.6 → −11.4 | −25.9 / −18.2 |
| imcRtools histoCAT | 18/18 (14+/4−) | +14.5 → +10.5 | +18.6 → +14.2 | +15.9 → +6.7 | −14.0 / −12.5 |
| Homogeneous spicyR (zero-int.) | 18/18 (14+/4−) | +6.3 → +6.0 | +15.6 → +16.2 | +13.1 → +13.2 | −27.1 / −8.4 |
| Inhomogeneous spicyR (zero-int.) | 18/18 (14+/4−) | +6.3 → +3.9 | +17.9 → +13.9 | +14.9 → +11.4 | −29.5 / −11.6 |
| Spatial GAM | 18/18 (12+/6−) | +18.3 → +11.0 | +16.8 → −10.7 | +4.9 → −20.3 | −25.6 / −22.9 |
| Tile, 25 $\mu$m | 12/18 (7+/5−) | +8.0 → +1.4 | +12.1 → −1.0 | +4.7 → −9.6 | −23.2 / −19.8 |
| Tile, 50 $\mu$m | 16/18 (10+/6−) | +12.0 → +3.6 | +15.7 → −2.9 | +3.9 → −11.8 | −25.8 / −20.5 |
| Inhomogeneous $K$ | 1/18 (1+/0−) | +2.3 → +2.1 | +3.2 → +1.5 | +2.2 → +1.8 | +1.0 / +0.9 |
| CRAWDAD, 25 $\mu$m | 18/18 (18+/0−) | +6.1 → +7.1 | +15.3 → +20.7 | +24.7 → +29.8 | +3.0 / +8.8 |
| CRAWDAD, 50 $\mu$m | 14/18 (10+/4−) | +6.0 → +4.1 | +9.7 → +8.7 | +14.4 → +12.3 | −6.3 / −8.6 |
| CRAWDAD, 100 $\mu$m | 12/18 (7+/5−) | +6.2 → +2.7 | +7.7 → +0.8 | +9.1 → −3.7 | −9.7 / −12.5 |

The whole-core pairs in METABRIC were CD8 T–epithelial, macrophage–epithelial, fibroblast–CD8 T, CD8 T–macrophage, CD8 T–B, and CD4 T–B. Basel contributed T–epithelial, macrophage–epithelial, stromal–T, T–macrophage, and T–B. We repeated the seven pairs without epithelium within non-epithelial cells. Effective patient denominators varied by workflow eligibility: graph/GAM/scale-aware workflows used 657 all-cell and 636 non-epithelial METABRIC patients (278 and 277 in Basel), whereas spicyR ranged from 446 (non-epithelial CD4 T–B) to 621/613 (Fib–CD8) METABRIC patients and as few as 140 Basel patients (T–B), and CRAWDAD ranged from 40 to 94 patients across individual contrasts (96 METABRIC and 100 Basel of 100 sampled cores eligible for non-epithelial analysis). Table S6 holds cores fixed.

**Table S3.** Exploratory locally adjusted conditional slopes in percentage points per additional epithelial neighbor. Panel A reports the base specification ($k = 12$ nearest neighbors within $65\,\mu$m); Panel B reports archived smoothing-neighborhood and contact-radius variants for the three primary T-cell targets (all 78 estimates across all 13 targets $\times$ 6 variants are exported in `results/c4_all_78_conditional_variants.csv`), demonstrating that nominal zero-association and equivalence conclusions depend on the smoothing specification.

**A. Base specification and exploratory subgroups**

| Target | Slope | 95% CI | $p_{\mathrm{T}}(0.15)$ | $p_{\mathrm{T}}(0.25)$ | $100\,\mu$m | $50\,\mu$m |
|---|---|---|---|---|---|---|
| MB B | $-0.085$ | $[-0.121, -0.048]$ | $< 0.001$ | $< 0.001$ | 0.14 | 0.27 |
| MB CD4 T | 0.018 | $[-0.080, 0.116]$ | 0.004 | $< 0.001$ | 0.27 | 0.60 |
| MB CD8 T | $-0.067$ | $[-0.125, -0.010]$ | 0.002 | $< 0.001$ | 0.23 | 0.48 |
| MB Endothelial | $-0.618$ | $[-0.734, -0.502]$ | 1.000 | 1.000 | 0.55 | 1.39 |
| MB Fibroblast | 0.807 | $[0.590, 1.023]$ | 1.000 | 1.000 | 0.90 | 2.05 |
| MB Macrophage | $-0.150$ | $[-0.252, -0.048]$ | 0.498 | 0.027 | 0.35 | 0.81 |
| MB Other | 0.095 | $[-0.013, 0.203]$ | 0.160 | 0.003 | 0.23 | 0.53 |
| Basel B | $-0.025$ | $[-0.053, 0.003]$ | $< 0.001$ | $< 0.001$ | 0.09 | 0.18 |
| Basel Endothelial | $-0.520$ | $[-0.637, -0.404]$ | 1.000 | 1.000 | 0.35 | 1.87 |
| Basel Macrophage | $-0.232$ | $[-0.344, -0.121]$ | 0.926 | 0.377 | 0.34 | 0.82 |
| Basel Other | 0.069 | $[0.010, 0.127]$ | 0.003 | $< 0.001$ | 0.13 | 0.31 |
| Basel Stroma | 0.834 | $[0.623, 1.045]$ | 1.000 | 1.000 | 0.86 | 1.82 |
| Basel T | $-0.125$ | $[-0.267, 0.017]$ | 0.364 | 0.042 | 0.57 | 2.17 |
| *Exploratory subgroups* | Slope | 95% CI | $p_{\mathrm{zero}}$ | | | |
| MB CD8 T ($ER^+$, $n = 475$) | $-0.041$ | $[-0.106, 0.025]$ | 0.223 | | | |
| MB CD8 T ($ER^-$, $n = 137$) | $-0.146$ | $[-0.282, -0.010]$ | 0.035 | | | |
| MB CD8 T (grades 1–2, $n = 279$) | 0.007 | $[-0.074, 0.088]$ | 0.866 | | | |
| MB CD8 T (grade 3, $n = 334$) | $-0.115$ | $[-0.199, -0.031]$ | 0.007 | | | |
| Basel T ($HR^+HER2^-$, $n = 174$) | $-0.168$ | $[-0.334, -0.002]$ | 0.048 | | | |
| Basel T (TNBC, $n = 47$) | 0.256 | $[-0.127, 0.639]$ | 0.185 | | | |

**B. Sensitivity to local smoothing specification and contact radius**

| Target | Specification | Slope | 95% CI | $p_{\mathrm{Holm}}$ | $p_{\mathrm{T}}$ |
|---|---|---|---|---|---|
| MB CD8 T | Base ($k = 12$, $65\,\mu$m) | $-0.067$ | $[-0.125, -0.010]$ | 0.068 | 0.002 |
| MB CD8 T | $k = 6$ nearest | $-0.055$ | $[-0.120, 0.010]$ | 0.245 | 0.002 |
| MB CD8 T | $k = 24$ nearest | $-0.082$ | $[-0.137, -0.026]$ | 0.013 | 0.008 |
| MB CD8 T | Ring (20–65$\,\mu$m) | $-0.096$ | $[-0.156, -0.036]$ | 0.005 | 0.039 |
| MB CD8 T | Contact $15\,\mu$m | $-0.015$ | $[-0.112, 0.081]$ | 1.000 | 0.003 |
| MB CD8 T | Contact $30\,\mu$m | $-0.028$ | $[-0.061, 0.005]$ | 0.380 | $< 0.001$ |
| Basel T | Base ($k = 12$, $65\,\mu$m) | $-0.125$ | $[-0.267, 0.017]$ | 0.158 | 0.042 |
| Basel T | $k = 6$ nearest | $-0.088$ | $[-0.234, 0.058]$ | 0.232 | 0.015 |
| Basel T | $k = 24$ nearest | $-0.165$ | $[-0.307, -0.023]$ | 0.061 | 0.119 |
| Basel T | Ring (20–65$\,\mu$m) | $-0.166$ | $[-0.322, -0.011]$ | 0.066 | 0.145 |
| Basel T | Contact $15\,\mu$m | $-0.130$ | $[-0.345, 0.085]$ | 0.462 | 0.136 |
| Basel T | Contact $30\,\mu$m | $-0.109$ | $[-0.181, -0.037]$ | 0.011 | $< 0.001$ |
| MB CD4 T | Base ($k = 12$, $65\,\mu$m) | 0.018 | $[-0.080, 0.116]$ | 0.717 | 0.004 |
| MB CD4 T | $k = 6$ nearest | $-0.015$ | $[-0.115, 0.085]$ | 0.773 | 0.004 |
| MB CD4 T | $k = 24$ nearest | 0.022 | $[-0.079, 0.123]$ | 0.665 | 0.007 |
| MB CD4 T | Ring (20–65$\,\mu$m) | 0.060 | $[-0.049, 0.169]$ | 0.528 | 0.052 |
| MB CD4 T | Contact $15\,\mu$m | $-0.014$ | $[-0.156, 0.127]$ | 1.000 | 0.030 |
| MB CD4 T | Contact $30\,\mu$m | 0.039 | $[-0.013, 0.091]$ | 0.380 | $< 0.001$ |

In Panel A, full-cohort intervals and two one-sided equivalence tests ($p_{\mathrm{T}}$) assume a spatially constant background share using the patient ratio-residual standard error in Note S1 ($n = 636$ eligible MB patients, comprising 613 positive-signal patients and 23 zero-signal patients across 26 zero-signal cores included under the zero-residual convention, and $n = 277$ Basel patients, all positive-signal), with estimated gradients at 100 and $50\,\mu$m in units of $10^{-3}\,\mu\mathrm{m}^{-1}$. Exploratory subgroup intervals (`upstream/run_conditional_diagnostics.py`, `inputs/conditional_subtype_het.csv`) use a distinct standard error—the sample standard deviation of subgroup patient scores $U_j$ scaled by the subgroup mean signal $\bar{D}_g$ and divided by $\sqrt{n_g}$—rather than the full-cohort ratio-residual formula, and the raw clinical metadata tables (`IMCClinical.csv`, `Basel_PatientMetadata.csv`) reside in the original Zenodo archives rather than the cleaned single-cell tables; four additional non-significant exploratory subgroup rows in `conditional_subtype_het.csv` (METABRIC Basal-like, Luminal A/B; Basel grades 1–2, grade 3; $p = 0.058$–$0.273$) did not reverse the full-cohort T-cell slopes. Holm adjustment within the seven MB and six Basel targets gave $p = 0.068$ and $0.158$ under the base smoother. In Panel B, $p_{\mathrm{T}}$ uses margin $\pm 0.15$ pp for METABRIC targets and $\pm 0.25$ pp for Basel T; `r15` and `r30` alter the contact radius (15 and $30\,\mu\mathrm{m}$) whereas `k6`, `k24`, and `ring` (20–$65\,\mu\mathrm{m}$ excluding the $20\,\mu\mathrm{m}$ contact disk) hold the $20\,\mu\mathrm{m}$ contact radius fixed. Panel B focuses on the three T-cell targets; among the additional targets displayed in Figure S1c (all 78 rebuilt estimates in `results/c4_all_78_conditional_variants.csv`), exploratory macrophage slopes attenuate near zero at the $30\,\mu\mathrm{m}$ radius (METABRIC macrophage $-0.150$ pp, Holm $p = 0.019$ at $20\,\mu\mathrm{m}$ vs. $-0.002$ pp, $p = 0.952$ at $30\,\mu\mathrm{m}$; Basel macrophage $-0.232$ pp, $p < 0.001$ vs. $-0.007$ pp, $p = 0.820$). Under `k24` and `ring`, METABRIC CD8 T Holm $p_{\mathrm{zero}}$ drops to 0.013 and 0.005 while Basel T nominal equivalence $p_{\mathrm{T}}(0.25)$ rises to 0.119 and 0.145; furthermore, under the base smoother, 18 of 277 leave-one-patient-out deletions in Basel push $p_{\mathrm{T}}(0.25)$ above 0.05 (range 0.021–0.065). With inverse-variance weighting of the two base T-cell slopes, the approximate pooled 80% minimum detectable effect under zero alternative bias was 0.076, 0.110, 0.145, and 0.248 pp at background slopes of 0, 0.05, 0.10, and 0.25 in units of $10^{-3}\,\mu\mathrm{m}^{-1}$.

**Table S4.** Rejection with and without planted associations (Panel A: single sections, including shared-`draw 0` and archived comparator checks; see Table S4 continued for Panels B–C). $N$ counts labelings.

**A. Same-type clustering in single sections (primary settings, shared `draw 0`, and archived comparators)**

| | | Uniform background | | | Smooth islands | | |
|---|---|---|---|---|---|---|---|
| Workflow | $N$ | $\gamma = 0$ | 0.04 | 0.15 | $\gamma = 0$ | 0.04 | 0.15 |
| Squidpy | 500 | 0.048 | 0.332 | 0.996 | 1.000 | 1.000 | 1.000 |
| imcRtools classic | 50 | 0.020 | 0.240 | 0.980 | 1.000 | 1.000 | 1.000 |
| imcRtools histoCAT | 50 | 0.020 | 0.200 | 0.980 | 1.000 | 1.000 | 1.000 |
| KAMP | 500 | 0.052 | 0.334 | 0.994 | 1.000 | 1.000 | 1.000 |
| Spatial GAM | 500 | 0.064 | 0.490 | 1.000 | 0.136 | 0.472 | 1.000 |
| Tile, 25 $\mu$m | 500 | 0.048 | 0.186 | 0.910 | 0.056 | 0.142 | 0.826 |
| Tile, 50 $\mu$m | 500 | 0.064 | 0.420 | 1.000 | 0.136 | 0.532 | 0.998 |
| Inhomogeneous $K$ | 500 | 0.082 | 0.254 | 0.886 | 0.060 | 0.094 | 0.700 |
| Smoothness score | 500 | 0.000 | 0.034 | 0.998 | 0.002 | 0.010 | 0.928 |
| *Shared `draw 0` sensitivity (identical 50 labelings across all eight primary settings)* | | | | | | | |
| Squidpy | 50 | 0.020 | 0.220 | 0.980 | 1.000 | 1.000 | 1.000 |
| imcRtools classic | 50 | 0.020 | 0.240 | 0.980 | 1.000 | 1.000 | 1.000 |
| imcRtools histoCAT | 50 | 0.020 | 0.200 | 0.980 | 1.000 | 1.000 | 1.000 |
| KAMP | 50 | 0.020 | 0.260 | 0.980 | 1.000 | 1.000 | 1.000 |
| Spatial GAM | 50 | 0.040 | 0.340 | 1.000 | 0.120 | 0.440 | 1.000 |
| Tile, 25 $\mu$m | 50 | 0.020 | 0.100 | 0.940 | 0.020 | 0.160 | 0.760 |
| Tile, 50 $\mu$m | 50 | 0.040 | 0.340 | 1.000 | 0.120 | 0.600 | 1.000 |
| Inhomogeneous $K$ | 50 | 0.080 | 0.180 | 0.900 | 0.000 | 0.060 | 0.620 |
| Centered global permutation | 500 | 0.056 | 0.568 | 1.000 | 1.000 | 1.000 | 1.000 |
| Cross-fitted local linear | 500 | 0.052 | 0.506 | 1.000 | 0.102 | 0.446 | 1.000 |

**A.** For type indicator $a_i$, we used a centered autologistic model with conditional log odds $\mathrm{logit}(p_i) + \gamma \sum_{j \in \mathcal{N}_i} (a_j - p_j)$ over 150 Gibbs sweeps (inclusive upper-tail tests, $p \leq 0.05$). Under a strict $p < 0.05$ cutoff (`results/c1_threshold_sensitivity.csv`), uniform weak-clustering rates drop for discrete permutation tests—imcRtools histoCAT from 0.200 to 0.160 (8/50; two exact $p = 0.05$ ties at patterns 4 and 37), Tile 25 $\mu$m from 0.186 to 0.166 (83/500), imcRtools classic from 0.240 to 0.220 (11/50), Inhomogeneous $K$ from 0.254 to 0.220 (110/500), and Tile 50 $\mu$m from 0.420 to 0.392 (196/500)—shifting the lowest primary setting from Tile 25 $\mu$m to imcRtools histoCAT while GAM remains 0.490 (strict range 0.160–0.490). The lower block shows (i) exact shared `draw 0` rates over the 50 common labelings (including both imcRtools statistics; on `cones_M0.005` peaks, shared `draw 0` rejection was 0.640 for Squidpy vs. 0.540 for imcRtools classic) and (ii) two archived non-package single-section comparators (`global_perm` centered indicator-product permutation and `cf_core_ll_h25_S5` five-split cross-fitted local linear) whose uniform weak-clustering rates (0.568 and 0.506) exceed the eight-setting primary range (0.186–0.490). For the auxiliary smoothness-frontier row, relative weak-clustering detection between $r$ and $2r$ reverses across the archived slope-allowance grid (`results/c1_smoothness_allowance_grid.csv`: $M = 0.001$ gives $r = 0.062$ vs. $2r = 0.034$; $M = 0.0005$ gives 0.148 vs. 0.198; design-informed $M = 0$ gives 0.188 vs. 0.284 at uniform-null rates 0.010 and 0.020). Across all 1,023 nonempty subsets of the ten shared draws (50 patterns per draw; full pairwise reversal/tie matrix for all eight ten-draw methods in `results/c1_draw_subset_pairwise.csv`), GAM trailed 50 $\mu$m tiles in 4 subsets (draw 8 alone 0.500 vs. 0.520, plus $\{0, 8\}$, $\{5, 8\}$, $\{0, 5, 8\}$) and tied in 7 (0 single- or two-draw-deletion reversals), KAMP (0.334) trailed Squidpy (0.332; 487/500 concordant decisions) in 352 subsets and tied in 159 (2/10 single-draw deletions—dropping draw 0 gave 0.342 vs. 0.344—and 13/45 two-draw deletions), 50 $\mu$m tiles trailed KAMP in 6 subsets, Squidpy in 5, and Inhomogeneous $K$ in 1, Inhomogeneous $K$ trailed 25 $\mu$m tiles in 1 subset (draw 5: 0.180 vs. 0.200), and `cf_core_ll_h25_S5` (0.506) trailed GAM (0.490) in 175 subsets and tied in 61 (0 single- or two-draw deletions; draw 4 gave 0.460 vs. 0.560).

**Table S4.** (continued) Rejection with and without planted associations in simulated cohorts (Panels B–C). $N$ counts simulated cohorts in B (C uses 100 simulated cohorts per setting).

**B. Opposing changes in two cell types within disks (moderate cohort)**

| | | Null | | Strength 0.58 | |
|---|---|---|---|---|---|
| Workflow | $N$ | 0.05 | 0.05/18 | 0.05 | 0.05/18 |
| Squidpy | 50 | 0.30 | 0.06 | 1.00 | 1.00 |
| imcRtools classic | 10 | 0.20 | 0.00 | 1.00 | 1.00 |
| imcRtools histoCAT | 10 | 0.10 | 0.00 | 1.00 | 1.00 |
| Homogeneous spicyR (zero-int.) | 50 | 0.36 | 0.12 | 1.00 | 1.00 |
| Inhomogeneous spicyR (zero-int.) | 50 | 0.82 | 0.40 | 1.00 | 1.00 |
| Spatial GAM | 50 | 0.24 | 0.04 | 1.00 | 0.98 |
| *Shared 10 replicates (replicates 0–9) and additional archived 100-replicate cohort comparators* | | | | | |
| Squidpy | 10 | 0.20 | 0.00 | 1.00 | 1.00 |
| imcRtools classic | 10 | 0.20 | 0.00 | 1.00 | 1.00 |
| imcRtools histoCAT | 10 | 0.10 | 0.00 | 1.00 | 1.00 |
| Homogeneous spicyR (zero-int.) | 10 | 0.30 | 0.20 | 1.00 | 1.00 |
| Inhomogeneous spicyR (zero-int.) | 10 | 0.80 | 0.20 | 1.00 | 1.00 |
| Spatial GAM | 10 | 0.30 | 0.10 | 1.00 | 1.00 |
| Inhomogeneous $K$ | 100 | 0.63 | 0.01 | 0.58 | 0.01 |
| Smoothness score ($r$: 20–65 $\mu$m, 3 splits) | 100 | 0.00 | 0.00 | 1.00 | 1.00 |
| Smoothness score ($r$ weighted, 3 splits) | 100 | 0.00 | 0.00 | 1.00 | 1.00 |
| Smoothness score ($2r$: 40–95 $\mu$m, 3 splits) | 100 | 0.00 | 0.00 | 0.98 | 0.60 |
| Smoothness score ($2r$ weighted, 3 splits) | 100 | 0.00 | 0.00 | 0.99 | 0.86 |
| Conditional score | 100 | 0.00 | 0.00 | 0.00 | 0.00 |
| Simple relabeling | 100 | 0.40 | 0.05 | 1.00 | 1.00 |

**C. Conditional score and core-intercept regression in the 40-core border experiment**

| Slope (percentage points per neighbor) | 0 | −0.4 | −0.8 | −1.2 |
|---|---|---|---|---|
| Conditional score with bias allowance | 0.00 | 0.03 | 0.44 | 0.89 |
| Conditional score without allowance ($M_Q = 0$) | 0.08 | 0.30 | 0.85 | 0.99 |
| Core-intercept regression (unprotected) | 0.06 | 0.90 | 1.00 | 1.00 |
| Coverage with allowance | 1.00 | 1.00 | 1.00 | 1.00 |

**B.** Two-sided rejection frequencies on the moderate sinusoidal cohort with opposing perturbations in 20 $\mu$m-diameter disks (strength 0.58). The middle block restricts all six standard workflows to the identical ten replicates (`0-9`) shared with imcRtools, where Squidpy (0.20) and GAM (0.30) reverse their 50-replicate ordering (0.30 vs. 0.24). Close null-rate rankings are unstable across matched replicate subsets (`results/c5_replicate_subset_pairwise.csv`): across all 1,023 nonempty subsets of the ten shared replicates, moderate-null GAM (0.30) trails imcRtools classic (0.20) in 192 subsets (removing replicates 4 and 5 gives 0.125 vs. 0.250) and rare-null homogeneous spicyR (0.50) trails histoCAT (0.40) in 128 subsets (removing replicates 1 and 5 gives 0.375 vs. 0.500); across all $\binom{50}{10} = 10{,}272{,}278{,}170$ size-ten subsets of the 50 moderate-null replicates, homogeneous spicyR (0.36) trails Squidpy (0.30) in 2,284,428,063 subsets (22.24%, e.g., replicates 20–29 give 0.20 vs. 0.30) and Squidpy (0.30) trails GAM (0.24) in 3,078,551,135 (29.97%), whereas inhomogeneous spicyR (0.82) never trails homogeneous spicyR (0 subsets). In the four additional archived standard-workflow scenarios in `inputs/cohort_standard_tools.csv` (`results/c5_all_scenarios_summary.csv`: `moderate_s0.50`, `moderate_s0.70`, `rare_s0.35`, and `rare_s0.50`), Squidpy, GAM, and both spicyR specifications all rejected in 50/50 replicates (1.00) at both thresholds (with GAM rare-null rate $2/50 = 0.04$). The bottom block appends the archived 100-replicate cohort comparators from the separate label stream, displaying all four archived smoothness-score variants (`inputs/sim_cohort.csv`, `results/c5_smoothness_window_sensitivity.csv`): unweighted $r$ ($(20, 65]\,\mu$m, split seed `base+2`) achieves 1.00/1.00 moderate and 1.00/0.96 (120/120 and 115/120) rare-cohort detection at strength 0.35 (null 0/100 and 0/120), auxiliary-weighted $r$ ($r$ weighted, holding out 20% of cells on seed `base+3` to weight cores by $\sqrt{\hat{p}_k \hat{p}_l}$ and splitting the remaining 80% on seed `base+4`) achieves 1.00/1.00 moderate and 1.00/1.00 (120/120 at both thresholds) rare detection (null 0/100 and 0/120), auxiliary-weighted

$2r$ ($(40, 95]\,\mu$m, holdout seed `base+3`, split seed `base+6`) achieves 0.99/0.86 moderate and 0.59/0.11 (71/120, 13/120) rare detection (null 0/100 and 0/120), whereas the selected unweighted $2r$ window (split seed `base+5`) achieves 0.98/0.60 moderate and 0.01/0.00 (1/120, 0/120) rare detection (swapping split seeds between $r$ and $2r$ retains 120/120 [117/120 at 0.05/18] vs. 2/120 [0/120]). We selected unweighted $2r$ as the primary exploratory specification because excluding $40\,\mu\mathrm{m} = 2r$ guarantees by the triangle inequality that smoothing neighbors of cell $i$ lie strictly farther than $20\,\mu$m from any contact partner $j$ of cell $i$ (eliminating second-order short-range leakage across split halves), at the cost of a larger transport allowance and substantially lower power on weak, intermediate, or rare signals: across the full archived moderate-cohort strength curve in `inputs/sim_cohort.csv` (strengths $0.30, 0.42, 0.50, 0.58, 0.70, 0.90$), unweighted $2r$ rejects in 0.00/0.00, 0.00/0.00, 0.36/0.01, 0.98/0.60, 1.00/1.00, and 1.00/1.00 at 0.05 and 0.05/18 (vs. 0.03/0.00, 0.74/0.29, 1.00/0.94, 1.00/1.00, 1.00/1.00, 1.00/1.00 for unweighted $r$, and 0.00/0.00, 0.10/0.00, 0.74/0.38, 0.99/0.86, 1.00/1.00, 1.00/1.00 for weighted $2r$). Inhomogeneous $K$ rejects slightly less often under the disk alternative (0.58) than under the null (0.63), and the conditional score (0.00) targets a distinct epithelial-conditional estimand.

**C.** In 100 border cohorts per setting ($M_Q = 0.5 \times 10^{-3}\,\mu\mathrm{m}^{-1}$), the bias-protected conditional score sacrifices power relative to unprotected core-intercept regression (`regress_t_05`: $0.06, 0.90, 1.00, 1.00$) in exchange for maintaining 100% nominal coverage under background gradients.

**Table S5.** CRAWDAD v1.0.1 with a shuffle width of 25 $\mu$m and a contact radius of 20 $\mu$m.

**A. Rare type $A$ with uniform baseline probability 0.10**

| | | Original | | Matched cells | |
|---|---:|---:|---:|---:|---:|
| Design | Shuffles | Mean $Z$ | Negative | Mean $Z$ | Negative |
| Null | 3 | −4.18 | 200/200 | −3.68 | 200/200 |
| Null | 10 | −4.16 | 200/200 | −3.91 | 200/200 |
| Null | 30 | −4.17 | 200/200 | −3.86 | 200/200 |
| $\gamma = 0.20$ | 3 | −3.43 | 198/200 | −3.02 | 184/200 |
| $\gamma = 0.20$ | 10 | −3.40 | 199/200 | −3.21 | 196/200 |
| $\gamma = 0.20$ | 30 | −3.41 | 199/200 | −3.18 | 195/200 |

**B. Same-type contacts with eight spatially varying cell types**

| Baseline weight | Mean $Z$ | Rejections |
|---:|---:|---:|
| 0.25 | −1.22 | 0/200 |
| 0.20 | −1.74 | 0/200 |
| 0.15 | −2.57 | 39/200 |
| 0.12 | −3.33 | 94/200 |
| 0.10 | −3.87 | 141/200 |
| 0.08 | −4.47 | 171/200 |
| 0.06 | −5.05 | 190/200 |
| 0.04 | −5.71 | 199/200 |

**Counting rule and seed sensitivity.** We used `crawdad` v1.0.1 (commit `986a2ce`) with `removeDups=TRUE` and `returnMeans=FALSE` under spatially uniform independent labeling with no imposed spatial interaction ($p_A = 0.10$). A focal cell can occur both at a buffer center and in an overlapping buffer; the observed count drops centers while retaining overlaps, whereas the shuffled count uses the first occurrence, and conditioning fixed 20 $\mu$m buffers on original focal positions can break equality between observed and shuffled proportions even under uniform labeling. Keeping identical intersection rows shifted the archived 3-shuffle uniform-labeling mean $Z$ from $-4.18$ to $-3.68$, but the shift direction depended on the permutation stream: across all 4,060 triples of the 30-shuffle run, 361/4,060 reversed the shift direction (matched minus original delta range $-0.280$ to $+1.334$, median $+0.266$; 520/4,060 under $\gamma = 0.20$), and holding the three original offsets fixed with seeds 25–27 gave $-4.11$ (original) vs. $-4.20$ (matched). By contrast, extreme negative rejection persisted across all prespecified 3-, 10-, and 30-shuffle runs (200/200 under both rules) and across all 4,060 uniform-labeling triples (original 200/200; matched 173–200/200). Under positive interaction ($\gamma = 0.20$), prespecified $P = 3$ negative rejections were 198/200 (original, mean $-3.43$) vs. 184/200 (matched, mean $-3.02$); holding the three original offsets fixed with seeds 25–27 gave original mean $Z = -3.35$ (198/200) vs. matched $-3.47$ (200/200; `results/rare_counterfactuals.csv`), reversing both the mean-$Z$ shift ($+0.41$ to $-0.12$) and rejection-count difference ($-14$ to $+2$). Across all 4,060 triples of the 30-shuffle run, original negative rejections ranged from 194 to 200 and matched from 77 to 200, with matching increasing negative rejections in 538/4,060 (13.3%) triples, tying in 422, and decreasing in 3,100 (count difference $-122$ to $+6$; e.g., triple $\{1, 5, 29\}$ gave 194 vs. 200 and $\{3, 12, 17\}$ gave 199 vs. 77; `results/c3_rare_seed_sensitivity.csv`). In an executable mechanistic counterfactual rebuilding focal buffers after relabeling (`analysis/rare_counterfactuals.R`, `results/rare_counterfactuals.csv`), the uniform-labeling mean $Z$ moved from $-3.68$ to $-0.001$ (0/200 rejections) and the $\gamma = 0.20$ mean moved to $+0.463$ (0/200 two-sided rejections), supporting fixed-buffer anchoring as a primary driver of the extreme rejection without establishing nominal calibration or detection power for a replacement procedure.

**Paired design, boundary bijection, Euclidean disks, and wider widths.** In A, 20 Poisson patterns $\times$ 10 draws yield 200 labelings per design; for each labeling, $Z$ scores are averaged over the prespecified shuffles and compared against CRAWDAD v1.0.1's operational rounded two-sided Bonferroni cutoff for four ordered pairwise tests among two cell types ($\bar{Z} \leq -2.50$; no labeling crossed $+2.50$). Using the exact normal quantile $z_{1-0.05/8} = 2.4977$ leaves all uniform-labeling counts unchanged (200/200) and shifts one positive-interaction cell ($\gamma = 0.20$, $P = 10$ matched: 197 vs. printed 196 due to pattern 12 draw 8 at $\bar{Z} = -2.4990$). Replacing CRAWDAD's 120-sided `sf::st_buffer` polygons with exact Euclidean 20 $\mu$m disks admitted 272 additional undirected edges across the 20 rare patterns (1,284,398 vs. 1,284,942 directed edges including self-hits; `results/crawdad_euclidean_rare.csv`), left all 200/200 uniform-labeling rejections intact, and shifted $\gamma = 0.20$ matched negative counts from 184/196/195 to 183/197/195 at $P = 3/10/30$. Closed-grid `st_intersects` plus first-hit `match()` produced 12/860 non-bijective boundary shuffle maps across all three runs ($P = 3$: 0/60; $P = 10$: 6/200; $P = 30$: 6/600; `results/rare_counterfactuals.csv`); enforcing disjoint single-tile boundaries or excluding non-bijective maps left all 200/200 uniform-labeling rejections intact. All 1,200 original single-shuffle scores at $P = 3$ agreed with archived scores within $10^{-10}$. Under the original rule at wider widths (50 and $100\,\mu$m), uniform-labeling rejections declined to 27/200 (mean $Z = -1.93$) and 0/200 (mean $Z = -0.65$), and positive-interaction ($\gamma = 0.20$) means were $-1.01$ and $+0.46$ with zero Bonferroni rejections.

**Eight-type setting.** In B, baseline log weights receive three Gaussian perturbations per type (scales 80–150 $\mu$m, amplitudes $[-2, 2]$) under independent labeling and the eight-type Bonferroni cutoff. Rejections rose as baseline weight fell, and none occurred among ordered cross-type pairs.

**Table S6.** Comparisons on the same cores. Patient-level test statistics are descriptive checks of sign and magnitude. The follow-up $p$-values in A are unadjusted.

**A. METABRIC fibroblast–CD8 T on 698 cores from 636 patients**

| | All cells | | | Non-epithelial cells | | |
|---|---|---|---|---|---|---|
| Workflow | Mean | $t$ | $p$ | Mean | $t$ | $p$ |
| Squidpy | +1.64 | +14.32 | $< 0.001$ | −0.60 | −8.17 | $< 0.001$ |
| imcRtools classic | +1.65 | +14.26 | $< 0.001$ | −0.60 | −8.20 | $< 0.001$ |
| imcRtools histoCAT | +2.21 | +18.22 | $< 0.001$ | +1.11 | +14.14 | $< 0.001$ |
| Spatial GAM | +1.09 | +16.75 | $< 0.001$ | −0.61 | −10.73 | $< 0.001$ |
| Tile, 25 $\mu$m | +0.57 | +11.99 | $< 0.001$ | −0.04 | −0.96 | 0.337 |
| Tile, 50 $\mu$m | +0.85 | +15.66 | $< 0.001$ | −0.13 | −2.88 | 0.004 |
| Inhomogeneous $K$ | +12,518.56 | +3.16 | 0.002 | +6,525.49 | +1.46 | 0.144 |

**B. T-cell–epithelial results at three CRAWDAD widths (pooled across orientations)**

| Cohort | Scores retained | Counting rule | Cores/patients | 25 $\mu$m | 50 $\mu$m | 100 $\mu$m |
|---|---|---|---|---|---|---|
| MB | Available | Original | 87/85 | +3.05 | −6.03 | −9.23 |
| MB | Jointly finite | Original | 87/85 | +3.01 | −6.04 | −9.24 |
| MB | Jointly finite | Matched | 87/85 | +0.24 | −6.40 | −9.46 |
| MB | All six | Original | 83/81 | +4.56 | −5.77 | −9.02 |
| MB | All six | Matched | 83/81 | +1.44 | −6.13 | −9.25 |
| Basel | Available | Original | 100/92 | +8.79 | −8.57 | −12.49 |
| Basel | Jointly finite | Original | 100/92 | +8.79 | −8.57 | −12.49 |
| Basel | Jointly finite | Matched | 100/92 | +4.52 | −8.82 | −12.50 |
| Basel | All six | Original | 100/92 | +8.79 | −8.57 | −12.49 |
| Basel | All six | Matched | 100/92 | +4.52 | −8.82 | −12.50 |

**C. Orientation-specific CRAWDAD results on identical complete cores**

| Cohort | Buffer orientation | Counting rule | Cores/patients | 25 $\mu$m | 50 $\mu$m | 100 $\mu$m |
|---|---|---|---|---|---|---|
| MB | T-cell-centered | Original | 83/81 | +5.46 | −6.31 | −9.19 |
| MB | Epithelial-centered | Original | 83/81 | −0.05 | −2.72 | −6.11 |
| MB | T-cell-centered | Matched | 83/81 | +1.48 | −7.12 | −9.54 |
| MB | Epithelial-centered | Matched | 83/81 | +0.62 | −2.02 | −5.95 |
| Basel | T-cell-centered | Original | 100/92 | +7.61 | −9.14 | −12.81 |
| Basel | Epithelial-centered | Original | 100/92 | +4.81 | −4.91 | −8.36 |
| Basel | T-cell-centered | Matched | 100/92 | +2.09 | −9.88 | −13.03 |
| Basel | Epithelial-centered | Matched | 100/92 | +5.30 | −3.87 | −7.93 |

**Reference population (A).** We intersected core and patient identifiers before computing each pair of summaries (`results/matched_698_ids.csv`). Fail-loud GAM checks confirmed 0 unexpected fitting errors across all 1,396 matched evaluations (1,324 fitted GAM models; 30 all-cell and 42 non-epithelial cores prescreened for low support). For imcRtools histoCAT, 36 of 698 cores in each reference population had zero observed fibroblast–CD8 T-cell contacts (26 with missing observed count `ct = NA` and 10 with `ct = 0`); enforcing our zero-score convention on all 36 undefined empty-support cores gave $t = +18.22$ (all cells) and $+14.14$ (non-epithelial), whereas script-level `NA`-filtered standardization without that check left 35 of the 36 empty cores at zero via missing-value/zero-SD safeguards while 1 core per population retained a strictly negative raw score (core 761 all cells $z_{\text{raw}} = -19.93$; core 317 non-epithelial $z_{\text{raw}} = -31.60$), yielding $+18.02$ and $+11.31$, and excluding all 36 zero-contact cores gave $+18.49$ and $+14.28$ across 605 patients (`results/matched_histocat_sensitivity.csv`). Excluding epithelial cells shifted the bounding-box tile origin on 471 of 698 cores; holding the all-cell physical grid origin fixed yielded non-epithelial $t = -1.05$ ($p = 0.292$) for 25 $\mu$m tiles and $t = -3.04$ ($p = 0.002$) for 50 $\mu$m tiles (`results/ref_scale_aware_fixed_origin.csv`). In exploratory unadjusted half-tile grid-phase shifts preserving the permutation RNG schedule (`results/ref_scale_aware_phase.csv`), non-epithelial 25 $\mu$m tile statistics varied across $+12.5\,\mu$m $x$, $y$, and $xy$ shifts ($t = -0.03$, $p = 0.973$; $t = -2.33$, $p = 0.020$; $t = -1.51$, $p = 0.133$), and varying the permutation seed multiplier from 2026 through 2035 at the $+12.5\,\mu$m $x$-shifted phase (`results/ref_scale_aware_phase_seeds.csv`) spanned $t = -0.22$ to $+0.14$ with 1/10 positive (seed 2032: $t = +0.143$, $p = 0.886$), confirming that the $25\,\mu$m non-epithelial direction is unresolved; by contrast, $50\,\mu$m tiles remained negative across all half-tile ($+25\,\mu$m) shifts ($t = -2.33$, $p = 0.020$; $t = -3.98$, $p < 0.001$; $t = -3.90$, $p < 0.001$) and all ten seed multipliers at $+12.5\,\mu$m $x$-shift ($t = -2.83$ to $-3.03$, all $p \leq 0.005$).

**Shuffle-width, orientation, 30-shuffle and fixed-offset triples, and geometry checks (B–C).** We sampled 100 cores per cohort (seed 2026) with three shuffles per width and two pair orientations (up to six scores per core-width). Before restricting to common cores, all 567 finite archived averages agreed within $10^{-8}$. Panel C separates T-cell-centered and epithelial-centered buffers on identical complete cores: in METABRIC (83 cores, 81 patients), the positive $25\,\mu$m original sign arose solely from T-cell-centered buffers ($t = +5.46$ vs. $-0.05$ for epithelial-centered), whereas Basel was positive in both orientations ($+7.61$ and $+4.81$). Across all 63 nonempty subsets of the six orientation–shuffle scores on complete cores, 4/63 original and 2/63 matched METABRIC subsets were negative at $25\,\mu$m (0/63 in Basel), and dropping the third T-cell shuffle shifted jointly finite METABRIC matched $25\,\mu$m $t$ from $+0.24$ to $-0.04$; by contrast, all 63/63 subsets remained negative at $50\,\mu$m in both cohorts. Rebuilding 30 shuffles per width (varying grid offsets and seeds jointly) and evaluating all 4,060 three-shuffle triples retaining both orientations (`analysis/tissue_triples.R`, `results/tissue_30shuffle_triples.csv`) showed that the original $25\,\mu$m statistic stayed positive in all 4,060/4,060 complete-core triples in METABRIC ($t = +1.34$ to $+8.96$) and Basel ($+1.46$ to $+14.90$), whereas the matched METABRIC $25\,\mu$m statistic was negative in 4/4,060 complete-core triples (range $-0.27$ to $+3.19$; minimum triple $\{15, 17, 19\}$) and in 81/1,666 triples retaining all 87 paired cores (range $-0.62$ to $+1.63$; Basel stayed positive in 4,060/4,060 triples, $+0.83$ to $+6.33$), while all supported triples stayed negative at $50\,\mu$m (4,060/4,060 on the 83 complete METABRIC cores; 4,009/4,060 supported on the 87 paired METABRIC cores; 4,060/4,060 on the 100 Basel cores) and $100\,\mu$m (4,060/4,060 under both masks and cohorts). Isolating RNG variation from grid-offset changes by holding the three prespecified $P = 3$ offsets $(0, w/3, 2w/3)$ fixed and enumerating all $30 \times 29 \times 28 = 24{,}360$ ordered distinct seed triples from 1–30 retaining both orientations (`results/tissue_fixed_offset_seeds.csv`; native per-core score matrices archived in `results/tissue_30shuffle_core_scores.csv.gz` and `results/tissue_fixed_offset_core_scores.csv.gz`) gave 1,220/18,114 negative matched METABRIC $25\,\mu$m assignments on the 87 paired cores under the native closed grid (range $-0.99$ to $+1.52$; seeds $(14, 15, 17)$ gave matched $t = -0.99$ vs. original $+3.37$; disjoint-grid reconstruction gives 1,210/18,114) with 0/18,114 original reversals, while all 24,360/24,360 complete-core assignments stayed positive under both rules in METABRIC and Basel, and all supported 50 and $100\,\mu$m assignments stayed negative (24,344 and 24,357 supported paired-core assignments in METABRIC; 24,360/24,360 complete-core assignments in both cohorts). Closed-grid boundary intersections yielded 15 non-bijective shuffle maps across 6 METABRIC cores and 68 across 34 Basel cores; enforcing disjoint single-tile boundaries gave $t = +3.05, -6.03, -9.23$ in METABRIC and $+8.81, -8.55, -12.50$ in Basel (`results/tissue_disjoint.csv`), and replacing `sf::st_buffer` polygons with exact Euclidean $20\,\mu$m disks gave original $t = +3.05, -6.03, -9.23$ in METABRIC and $+8.87, -8.51, -12.46$ in Basel (`results/tissue_euclidean_disk.csv`).

### Supplementary Note S1. Exploratory sensitivity to spatial variation

The two exploratory calculations below answer different questions and are excluded from the ten-workflow benchmark count in Table 1 of the main text. The smoothness score allows spatial variation in both cell fractions; the conditional score fixes the location of every epithelial cell and varies the background composition of the remaining cells.

#### How much variation in cell fractions can the association tolerate?

Within each core, we randomly assigned each cell to one of two groups with equal probability. For each type, we subtracted a weighted average of indicators in the same group at distances greater than $2r = 40\,\mu\mathrm{m}$ and at most $95\,\mu\mathrm{m}$ (selected over the shorter $(20, 65]\,\mu\mathrm{m}$ window so that, by the triangle inequality, every smoothing neighbor of cell $i$ lies strictly farther than $r = 20\,\mu\mathrm{m}$ from any contact partner $j$ of cell $i$; Table S4B compares the $r$, $2r$, and auxiliary-weighted $2r$ cohort variants side by side). At least three eligible neighbors were required. With at most 12 candidates we used equal weights; otherwise we assigned each of the nearest 12 a weight proportional to $d_{13} - d_i$, where $d_i$ is the distance to the $i$th nearest eligible neighbor. Ties giving a zero sum received equal weights.

For each pair of contacting cells in different groups, we multiplied the two residuals, averaging over the two assignments of the types to the endpoints. We multiplied the sum by four and averaged over five random splits in single-section and tissue analyses (`run_single_section_benchmark.py`, `run_application_checks.py`) and three splits in the simulated cohort benchmark (`run_cohort_simulations.py`; recomputing the moderate cohort with five splits leaves the null unchanged at 0.00/0.00 and shifts strength-0.58 detection from 0.98/0.60 to 0.99/0.66) to obtain a core score $U$. We computed a second sum $B$ in the same way, replacing each residual with the weighted mean distance to the neighbors used for smoothing. Pairs with an unusable endpoint were omitted.

Suppose local fractions change by at most $M$ per micrometer. The expected residual at either endpoint is bounded in magnitude by $M$ times its weighted mean distance, yielding an allowance of $M^2B$ for the absolute mean of the core score. For each sign of the alternative we summed the signed scores minus allowances within each patient and computed a one-sample $t$ statistic across patients, doubling the smaller upper-tail probability (capped at one). The fixed-slope analysis used $M = 0.001\,\mu\mathrm{m}^{-1}$ in tissue with Holm adjustment over 18 comparisons (five negative contrasts survived). Across all ten archived smoothness-score variants in `inputs/core_sums/checks_scores_*.csv` (base, `f0`, `k6`, `k24`, contact radii `r15` and `r30`, and four additional split seeds `seed1`–`seed4`; complete direction and Holm-$p$ matrix in `results/s1_smoothness_variants.csv`), all five base negative discoveries persisted under `f0`, `k6`, `k24`, `r15`, and all four split seeds while only two (Basel T–epithelial and non-epithelial stromal–T) survived at `r30`, and exactly one raw patient-score direction changed across all 180 contrast-variant cells: the non-significant METABRIC all-cell CD8 T–B contrast shifted from $U = +486.7$ at $20\,\mu\mathrm{m}$ to $-101.1$ at $15\,\mu\mathrm{m}$ (Holm $p = 1.00$ at both radii). Separately, comparing the archived shorter smoothing window $r$ ($(20, 65]\,\mu\mathrm{m}$) against $2r$ ($(40, 95]\,\mu\mathrm{m}$) in `inputs/summary_18_comparisons.csv` (`results/s1_summary18_r_vs_2r.csv`) retained the exact same five Holm-significant discoveries (5/18) and showed a window-induced direction reversal on the same non-significant METABRIC all-cell CD8 T–B contrast ($U_{2r} = +486.7$ vs. $U_r = -174.6$, Holm $p = 1.00$ under both; persisting when split seeds are held common, distinct from the `r15` contact-radius reversal).

**Gradient multiplier.** For each cell type and core, we fitted local linear regressions of the type indicator on position using Gaussian weights, subtracted estimated Bernoulli labeling-noise variance (using a $25\,\mu\mathrm{m}$ smoother for all-label estimates and a $50\,\mu\mathrm{m}$ smoother for the 20% held-out auxiliary-fold `f0` estimates in `upstream/run_application_checks.py`, with auxiliary folds below 30 cells assigned zero gradient and noise terms), truncated at zero, and took the square root. For core gradients $G_1$ and $G_2$, multiplier $c$ sets the core allowance to $c^2G_1G_2B$. Bisection found the largest $c$ retaining an individual two-sided rejection at 0.05. Figure S1a shows all-label multipliers ($c < 1$ at 25 and $35\,\mu\mathrm{m}$ for all five Holm-surviving contrasts). Comparing all-label calibration against held-out auxiliary-fold calibration (`labels = f0` noise-corrected and `f0_uncorrected` in `inputs/application_calibration.csv`, `results/s1_calibration_all_vs_f0.csv`) at common 50 and $100\,\mu\mathrm{m}$ bandwidths shows that for Basel all-cell macrophage–epithelial at $50\,\mu\mathrm{m}$, $c^*$ drops from 1.147 (all labels) to 0.976 under noise-corrected held-out calibration (losing individual rejection at $c = 1$, $p = 0.136$; applying a common $25\,\mu\mathrm{m}$ noise smoother to the held-out fold further lowers Basel macrophage–epithelial to 0.803 and moves METABRIC CD8 T–epithelial from 1.157 to 0.951) and 0.187 without noise correction; across the other four displayed contrasts at $50\,\mu\mathrm{m}$, noise-corrected held-out $c^*$ ranges from 0.109 (Basel stromal–T) to 1.287

(METABRIC macrophage–epithelial), while all five remain above 1 at 100 $\mu$m (1.358–2.602). Because all-label gradients are estimated from the same labels as the test statistics, these multipliers are strictly descriptive.

##### What remains after fixing the epithelial positions?

For each non-epithelial cell we recorded a target indicator and the number of epithelial neighbors, removing a local average from each variable within 65 $\mu$m (base specification: $k = 12$ nearest neighbors; variants `k6`, `k24`, and `ring` 20–65 $\mu$m are compared in Table S3B). For patient $j$, let $U_j$ denote the sum of products of the two residuals over all cores and $D_j$ the sum of squared residual neighbor counts. With $J$ patients, the slope and its standard error in probability units are

$$\hat{\theta} = \frac{\sum_j U_j}{\sum_j D_j}, \qquad \mathrm{SE}(\hat{\theta}) = \frac{\sqrt{\dfrac{J}{J-1} \sum_j (U_j - \hat{\theta} D_j)^2}}{\sum_j D_j}.$$

Multiplying by 100 gives percentage points per additional epithelial neighbor. Pointwise intervals and constant-share two one-sided equivalence tests (analytical margins $\pm 0.15$ pp in METABRIC and $\pm 0.25$ pp in Basel) use the $t$ distribution with $J - 1$ degrees of freedom; zero-slope tests use patient scores $U_j$ under the null. Exploratory clinical-subgroup intervals in Table S3A (`upstream/run_conditional_diagnostics.py`) instead compute $\mathrm{SD}(U_j/\bar{D}_g)/\sqrt{n_g}$ across subgroup patients (where $\bar{D}_g$ is the subgroup mean signal). As documented in Table S3B, nominal Holm zero-association $p$-values and Basel equivalence $p$-values vary across local smoothing specifications.

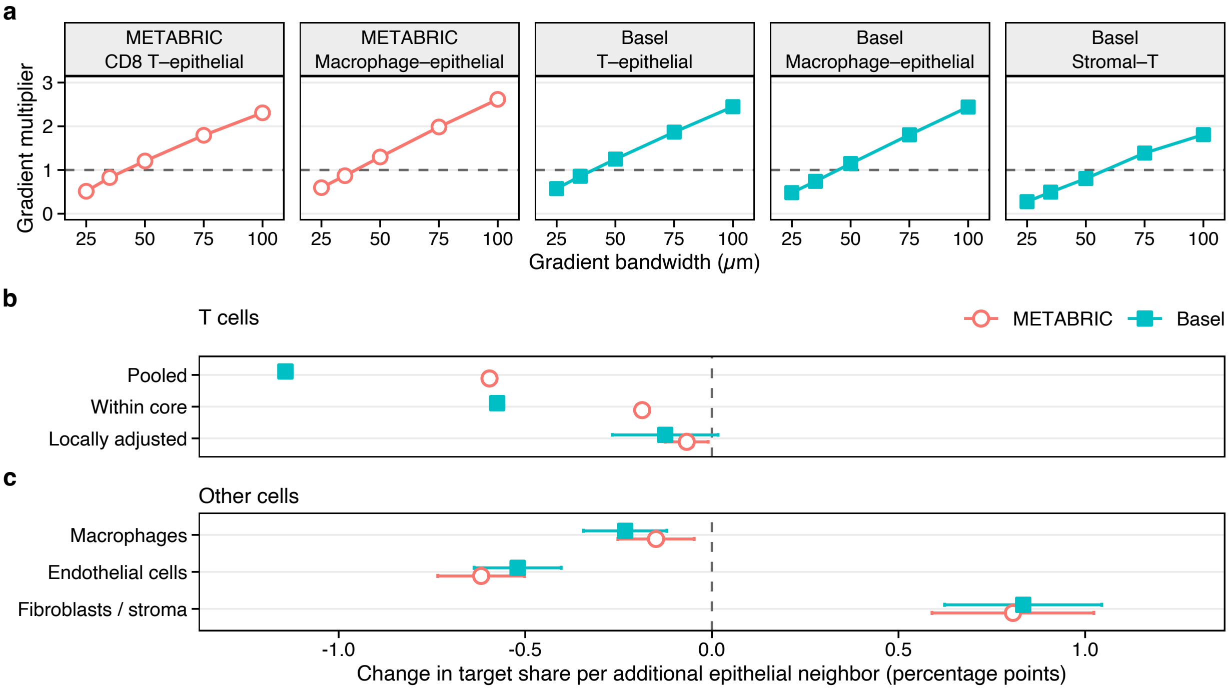


**Figure S1.** Exploratory sensitivity to local composition. (a) For each of the five contrasts significant after Holm adjustment at the fixed slope limit ($M = 0.001\,\mu\mathrm{m}^{-1}$), points show the largest all-label gradient multiplier retaining an individual rejection at 0.05 (under held-out auxiliary-fold noise-corrected calibration at $50\,\mu\mathrm{m}$, Basel macrophage–epithelial drops from 1.147 to 0.976, losing rejection at $c = 1$; Note S1 and `results/s1_calibration_all_vs_f0.csv`). Values below one (dashed line) indicate that allowing the full estimated gradients removes the rejection. Only the stromal–T-cell contrast excludes epithelium from the reference population. (b) Slopes for CD8 T cells in METABRIC and all T cells in Basel under the base smoother. (c) Locally adjusted base slopes for other targets (last row: fibroblasts in METABRIC, stromal cells in Basel; macrophage slopes attenuate near zero at $30\,\mu\mathrm{m}$, Table S3B and `results/c4_all_78_conditional_variants.csv`). Bars give pointwise 95% intervals under a constant background share; see Table S3B for smoothing-variant sensitivity.

**Allowance for spatial variation.** With epithelial positions fixed, each conditional score is a zero-sum weighted sum of target indicators. Bias is bounded by transporting positive coefficient mass to negative mass using the smaller of the minimum Delaunay transport cost and the smoothing-weight cost. Table S3A averages target-share gradients weighted by these costs; at $50\,\mu\mathrm{m}$, T-cell gradients were 0.48 (METABRIC) and 2.17 (Basel) in units of $10^{-3}\,\mu\mathrm{m}^{-1}$, exceeding the largest slope limit (0.25) examined in the pooled detection calculation, so equivalence remains unresolved at tissue-measured gradients.
